# Compartmentalization of Epstein–Barr virus-associated immunity in multiple sclerosis

**DOI:** 10.64898/2026.12.08.772446

**Authors:** Amir Asiaee, Belinda Kaskow, Allan G. Kermode, Elizabeth J. Phillips, Simon A. Mallal

**Affiliations:** Department of Biostatistics, Vanderbilt University Medical Center, Nashville, TN, USA; Department of Biomedical Informatics, Vanderbilt University Medical Center, Nashville, TN, USA; Perron Institute for Neurological and Translational Science, Nedlands, Western Australia, Australia; Personalised Medicine Centre, Murdoch University, Perth, Western Australia, Australia; Medical School, School of Biomedical Sciences, The University of Western Australia, Perth, Western Australia, Australia; Department of Medicine, Division of Infectious Diseases, and Center for Drug Safety and Immunology, Vanderbilt University Medical Center, Nashville, TN, USA; Institute for Immunology and Infectious Diseases, Murdoch University, Perth, Western Australia, Australia

**Keywords:** multiple sclerosis, Epstein–Barr virus, B cells, cerebrospinal fluid, T-cell receptor, human leukocyte antigen

## Abstract

Epstein–Barr virus infection precedes nearly all cases of multiple sclerosis, yet lifelong viral persistence rarely culminates in neurological disease. How the immune mechanisms governing viral containment relate to those underlying clinical relapse and intrathecal inflammation remains poorly understood.

We integrated 10 publicly available human datasets encompassing population-scale immunogenetics and viral serology, longitudinal B-cell transcriptomes, paired blood and cerebrospinal fluid single-cell profiles, and T-cell receptor repertoires. Analyses accounted for sequencing-platform confounding, unequal repertoire sampling depth, and selection bias in antigen-stimulation assays.

Across eight Epstein–Barr virus-to-multiple sclerosis biobank pairings, human leukocyte antigen (HLA) class I *HLA-A* associations with blood viral DNA and disease susceptibility were concordant, largely anchored by protective *HLA-A*02:01*. In contrast, the major disease-associated class II alleles *HLA-DRB1*15:01* and *HLA-DQB1*06:02* conferred susceptibility with little corresponding increase in circulating viral DNA. Across 22 class II alleles, viral DNA associations correlated positively with antibodies against lytic capsid antigens yet negatively with antibodies against latent Epstein–Barr nuclear antigen 1 (latent minus lytic correlation difference, *−*0.995; adjusted *P* = 0.0047). In longitudinal samples collected within 90 days before relapse, circulating B cells upregulated costimulatory and survival programs in 16 of 18 patients alongside increased classical class I gene expression. Single-cell blood B-cell analyses distinguished CD11c-high activated memory B cells enriched for costimulatory molecules from atypical B cells enriched for multiple sclerosis genetic susceptibility genes. Both patients and controls exhibited a *GZMK*- and *CXCR6*-associated T-cell surveillance program in cerebrospinal fluid. However, patients with multiple sclerosis or clinically isolated syndrome exhibited higher intrathecal CD4^+^ T-cell expression of B-cell-helping genes (*ICOS*, *PDCD1*, and *CXCL13*). In parallel, patient cerebrospinal fluid showed higher myeloid HLA class II expression alongside lower border-associated macrophage proportions. Depth-matched repertoire analysis identified intrathecal CD4^+^ clonal expansion relative to paired blood, while publicly documented Epstein–Barr virus-specific T-cell receptors matched only five of 3,198 cerebrospinal fluid CD8^+^ T cells.

These findings support a compartmentalized model of Epstein–Barr virus-associated multiple sclerosis in which genetic determinants of viral containment are partly distinct from immune programs associated with relapse and intrathecal inflammation. Peripheral B-cell costimulation and intrathecal CD4^+^ helper and myeloid antigen-presentation programs emerge as candidate biomarkers for longitudinal disease monitoring and prospective mechanistic trials.

## Introduction

Epstein–Barr virus (EBV) is a B-lymphotropic human gammaherpesvirus that establishes lifelong latency in memory B lymphocytes. Primary EBV infection precedes clinical onset in nearly all cases of multiple sclerosis (MS), and depleting circulating CD20^+^ B cells potently suppresses focal inflammatory relapses ^1–3^. Yet more than 90% of adults carry persistent EBV without ever developing central nervous system (CNS) autoimmunity. Resolving this paradox requires distinguishing immune mechanisms that govern peripheral viral containment from those that underlie pre-relapse immune activation and intrathecal inflammation. Genetic susceptibility, viral reservoir control, impending clinical relapse, and established cerebrospinal fluid (CSF) inflammation represent distinct biological processes that have often been treated as one systemic viral-load axis. Within the major histocompatibility complex (MHC) region ^4^, the protective human leukocyte antigen (HLA) class I allele *HLA-A*02:01* lowers both MS risk ^5^ and blood EBV DNA detection (viral reads in whole-genome sequencing) ^6^. By contrast, the primary MS risk allele *HLA-DRB1*15:01* raises MS odds nearly fourfold (additive odds ratio 3.92, 95% CI 3.74–4.12)^5^. Yet both *HLA-DRB1*15:01* and its linked *HLA-DQB1*06:02* allele show near-null associations with adult blood EBV DNA positivity (log-odds +0.079 and +0.075 in UK Biobank; *−*0.020 for both in All of Us) ^6^. Conversely, *HLA-DRB1*04:04* shows the strongest UK Biobank association with blood EBV DNA positivity ^6^ alongside only a modest marginal MS association in FinnGen Release 12 (log-odds +0.166). Population sequencing implicates class I and class II variation broadly in persistent blood EBV DNAemia ^7^. However, Mendelian randomization detects no evidence of a direct causal effect of genetically predicted blood EBV read positivity ^6^ or blood viral load ^8^ on MS. Because venipuncture EBV DNA reflects circulating viral containment rather than lymphoid-follicle or CNS-border reservoirs, it cannot by itself track the immune checkpoints that drive MS initiation and relapse.

Experimental studies implicate several cellular pathways linking EBV-infected B cells to CNS injury, yet the connecting checkpoints across disease stages remain unresolved. In the longitudinal CLIMB cohort (Comprehensive Longitudinal Investigation of Multiple Sclerosis at the Brigham and Women’s Hospital), blood CD19^+^ B cells were sampled up to 90 days before clinical relapse ^9^. Relative to remission, pre-relapse samples showed higher expression of host transcripts linked to EBV latent membrane protein 1 (*LMP1*) and expansion of CD11c^+^ atypical B cells ^9^. Mechanistic studies define three non-exclusive routes of B-cell-driven CNS injury. First, in viral–self cross-recognition, clonally expanded CSF antibodies bind both Epstein–Barr nuclear antigen 1 (EBNA1) and GlialCAM ^10^, while EBNA1-reactive T cells cross-react with the CNS chloride channel anoctamin-2 (ANO2) ^11^. Second, in altered self-peptide presentation, memory B cells activate autoreactive CD4^+^ T cells in an HLA-DR-dependent manner ^12^, and EBV-reprogrammed *HLA-DR15* complexes display self-peptides—such as myelin basic protein and the signaling protein RASGRP2—without viral sequence homology ^13^. Third, in local niche amplification, EBV expands CNS-homing T-bet^+^ CXCR3^+^ B cells that recruit inflammatory T cells in humanized mice ^14^, while *LMP1* rescues myelin-capturing CNS B cells from deletion^15^. In parallel, untreated MS blood shows enriched CD4^+^ T-cell responses to late-lytic EBV antigens ^16^. In brain tissue, active perivascular cuffs appose B cells, CD4^+^ T cells, antibody-secreting cells, and myeloid macrophages with sparse local *LMP1* ^17^. Across the blood–CSF border, single-cell and T-cell receptor (TCR) studies report intrathecal IgG memory B cells^18^ and cytotoxic CD4^+^ helper T cells ^19^. Others identify expanded clones reactive to autologous EBV-infected B-cell lines^20^, granzyme-K (*GZMK* ^+^) tissue-surveillance T cells, and EBV-reactive receptors ^21–24^. However, three recurring technical artifacts obscure how these findings connect across cohorts. Longitudinal bulk RNA-seq can confound clinical visit state with sequencing instrument. Blood samples yield far more sequenced T cells than paired CSF samples, artificially deflating unadjusted CSF clonality. Finally, antigen-stimulated TCR screens often reuse the same blood sample both to select responsive clones and as the baseline for CSF enrichment.

Keystone Epitope Theory proposes that lifelong carriage of human-adapted pathogens focuses the T- and B-cell repertoire onto a constrained set of dominant epitopes^25–27^. In this framework, focused antiviral immunity creates risk of tissue injury when those receptors encounter cross-reactive or altered self-peptides inside a permissive tissue niche, shaping where persistent pathogens emerge under immune perturbation ^26–28^. Prior immunogenetic work established this mechanism in abacavir hypersensitivity, where *HLA-B*57:01* screening prevents self-peptide-driven T-cell injury^29;30^. Subsequent studies showed how peptide trimming, ligandome shifts, T-cell versus natural killer receptor partitioning, structural TCR modeling, herpesvirus motif convergence, and testing-effort biases shape antigen hierarchies ^31–36^. Clinical MS studies point in the same direction, linking focal blood–brain barrier disruption, cervical lymph-node EBV signatures, HLA-stratified EBV T-cell phenotypes, and proinflammatory EBV antibody activity to disease activity ^37–40^. Yet how genetic susceptibility, pre-relapse peripheral B-cell activation, and post-diagnosis intrathecal inflammation fit into one coherent cross-stage framework remains untested in harmonized human data.

Here, we integrate 10 open-access human datasets spanning population biobank HLA genetics and serology, longitudinal blood B-cell transcriptomes, three paired blood–CSF single-cell cohorts, and single-cell *αβ* and stimulated bulk TCR*β* repertoires (Table 1; Fig. 1A). Accounting for sequencing-platform confounding, unequal repertoire sampling depth, and selection bias in antigen-stimulation assays allows us to evaluate three biological axes: inherited viral containment versus MS susceptibility, pre-relapse peripheral B-cell activation, and intrathecal immune remodeling. Specifically, we test five linked questions. First, we identify pre-relapse costimulatory and antigen-presentation transcript shifts in peripheral blood B cells on a single sequencing platform. Second, we separate diagnosis-shared blood-to-CSF T-cell surveillance shifts from depth-matched intrathecal T-cell clonal expansion in MS and clinically isolated syndrome (CIS). Third, we test whether MS/CIS CSF establishes a distinct B-cell-helping CD4^+^ T-cell and MHC class II-high myeloid niche. Fourth, we test CSF EBV TCR enrichment using independent held-out blood sequencing reads and a curated public database of verified EBV and autoantigen receptors. Fifth, we test whether biobank HLA class I viral control diverges from opposing class II associations with latent EBNA1 versus lytic capsid antibodies. We performed clinical tests at the donor level and genetic regressions at the allele level. Study-wide Benjamini–Hochberg correction adjusted jointly across all 833 finite tests in our prespecified ledger (Table 2; dedicated exploratory screens are noted below).

**Figure 1.**
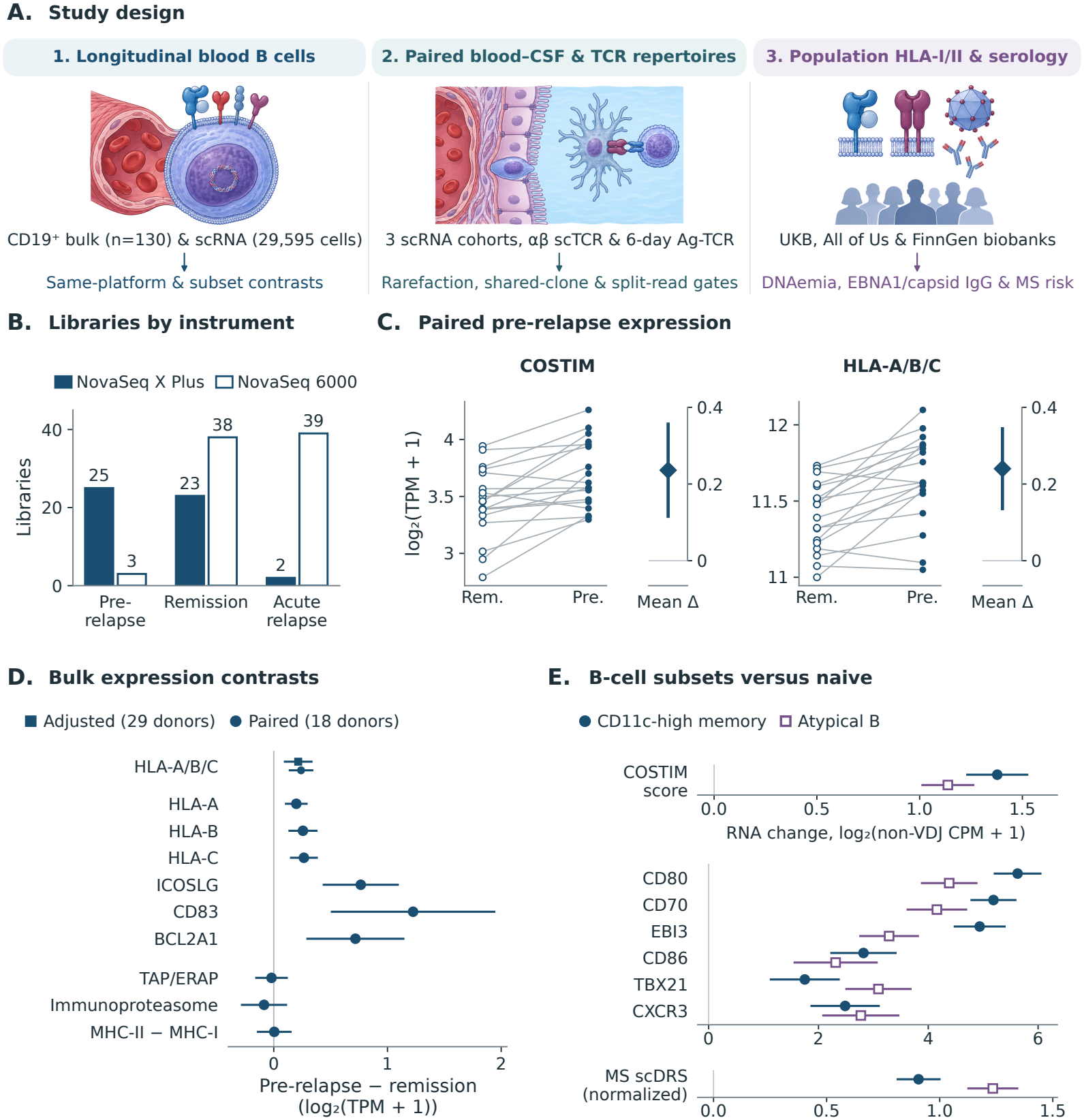
Same-instrument longitudinal pairing isolates pre-relapse peripheral B-cell costimulation and classical MHC class I upregulation. **A.** Three-compartment study design linking longitudinal blood CD19^+^ B-cell bulk and single-cell transcriptomes (left), paired blood–CSF single-cell RNA-seq, paired *αβ* scTCR-seq, and 6-day antigen-stimulated TCR*β* repertoires (center), and biobank HLA class I and class II associations with blood EBV DNAemia, antigen-specific IgG serology, and MS risk (right). **B.** Distribution of all 130 CLIMB CD19^+^ B-cell bulk RNA-seq libraries across clinical states and Illumina sequencing instruments (NovaSeq X Plus, filled navy; NovaSeq 6000, open). **C.** Paired within-donor trajectories across the 18 strict NovaSeq X Plus RRMS donor pairs (remission to pre-relapse; gray lines) alongside mean shifts and 95% confidence intervals (diamonds and whiskers) for the 22-gene costimulatory module (*COSTIM*; rising in 16 of 18 donors, +0.236, exact *P* = 0.000717, pooled *q* = 0.00695) and the classical MHC class I heavy-chain triad (*HLA-A/B/C*; +0.240, exact *P* = 0.000160, pooled *q* = 0.00191). **D.** Pre-relapse minus remission log_2_(TPM + 1) estimates and 95% confidence intervals across the 29-donor covariate-adjusted NovaSeq X Plus RRMS cohort (square, shown for the *HLA-A/B/C* triad: +0.215, *P* = 0.00164, pooled *q* = 0.0147) and the 18 paired NovaSeq X Plus donors (circles) for surface heavy-chain and costimulatory genes versus intracellular peptide-loading/trimming (*TAP1/2*, *TAPBP*, *ERAP1/2*), immunoproteasome (*PSMB8/9/10*), and MHC class II minus class I balance controls. **E.** Matched within-donor B-cell subset minus naive B-cell contrasts across 29,595 single B cells from 36 CLIMB donors (*≥* 10 cells per subset; 28 CD11c-high memory vs. naive pairs and 29 atypical vs. naive pairs) comparing CD11c-high activated memory B cells (filled circles) and atypical B cells (open squares) on module expression, costimulatory and homing transcripts, and normalized polygenic MS single-cell disease relevance score (scDRS).

**Table 1.** Human cohorts, single-cell atlases, T-cell receptor screens, and population HLA resources analyzed. Each resource is grouped by anatomical compartment and matched to its assay readout, sample scale, and primary role (repository accessions appear in Data availability). UKB, UK Biobank; AoU, All of Us; CSF, cerebrospinal fluid; PB, peripheral blood; RRMS, relapsing–remitting multiple sclerosis; CIS, clinically isolated syndrome; IIH, idiopathic intracranial hypertension; OND, other neurological disease; HC, healthy control; WES, whole-exome sequencing.

| **Cohort** | **Specimen and assay** | **Sample scale** | **Primary role in study** |
|---|---|---|---|
| *Peripheral blood B-cell compartment* |  |  |  |
| CLIMB longitudinal RRMS<sup>9</sup> | Purified CD19<sup>+</sup> B-cell bulk RNA-seq and viral qPCR | 130 libraries across 70 donors; 25 qPCR donors | Same-platform pre-relapse vs. remission pairing (18 pairs; 29 adjusted donors) and separate acute-relapse arm (42 donors) |
| CLIMB single-cell B cells<sup>9</sup> | Droplet scRNA-seq of blood B-cell subsets + MS scDRS | 29,595 B cells across 36 donors (52 libraries) | Within-donor subset-versus-naive comparisons separating costimulation from MS genetic enrichment |
| *Paired blood–CSF single-cell and T-cell receptor compartment* |  |  |  |
| UCSF paired scRNA-seq<sup>18</sup> | Paired CSF and PB scRNA-seq + sorted B-cell libraries | 16 paired donors (12 MS/CIS, 4 controls); 6 sorted RRMS pairs | Blood-to-CSF T-cell border-surveillance shift and MS/CIS vs. control helper and myeloid niche contrasts |
| UCSF paired *αβ* scTCR-seq<sup>23</sup> | Paired CSF and PB single-cell *αβ* TCR + 4-digit donor HLA | 55,772 T cells across 18 HLA-typed donors | Depth-equalized CD4<sup>+</sup>/CD8<sup>+</sup> clonality, shared-clonotype imprinting (11 MS/CIS), and donor-HLA-matched public EBV check |
| Münster whole-leukocyte scRNA-seq<sup>19</sup> | Paired CSF and PB scRNA-seq in early MS vs. IIH | 22 libraries across 12 donors (65,326 author-QC cells) | Independent replication of blood-to-CSF T-cell shift (10 pairs) and direct CSF helper/myeloid niche (6 MS vs. 6 IIH) |
| Baier full-length scRNA-seq<sup>41</sup> | Full-length paired CSF and PB CD3<sup>+</sup> FLASH-seq | 482 single cells across 3 MS/CIS donors | Directional full-length validation of blood-to-CSF T-cell border shift (3 CD4<sup>+</sup> and 1 CD8<sup>+</sup> pairs) |
| UTHealth stimulated TCR repertoires<sup>20</sup> | Ex vivo CSF/PB and 6-day LCL, EBV-lysate, and influenza TCR*β* | 107 libraries across 16 donors (8 MS, 4 OND paired; 4 HC PB) | Split-read blood cross-fitting to measure baseline-reuse bias and held-out CSF EBV clone enrichment |
| Curated human TCR*β* reference panel<sup>11;21;42–44</sup> | Multimer- or clone-verified viral and autoantigen TCR*β*–HLA records | 5,284 verified exact-*TRBV* records (1,348 EBV; 13 autoantigen) | Non-circular public TCR screen (excluding UCSF discovery entries) and donor HLA restriction audit |
| *Population HLA class I and class II genetics and serology* |  |  |  |
| Blood EBV DNA and serology<sup>6;7</sup> | Classical HLA associations with blood EBV DNA, HHV-7 DNA, and EBV IgG | UKB (360,764–490,560), AoU (184,948–245,394), IgG (7,560–8,285) | Class I vs. class II viral-burden slopes and matched 18/22-allele EBNA1, ZEBRA, EA-D, VCA-p18, and HHV-7 correlations |
| MS HLA genetics (FinnGen R12<sup>45;46</sup>; UKB WES<sup>47</sup>) | Classical HLA associations with MS and demyelinating disease | FinnGen R12 (2,926 cases / 495,931 controls); UKB WES (2,363 / 427,459) | Allele-level MS-on-EBV regressions (up to 139 alleles), family-clustered intervals, and serological skew models |

**Table 2.** Primary cross-compartment contrasts, sample denominators, and multiplicity-adjusted evidence. All tests operate at the independent donor or HLA two-field allele/one-field family level. Pooled *q* adjusts jointly across all 833 eligible finite tests (of 853 ledger rows) spanning the five study analyses (see Data availability). Percentage-point contrasts are denoted pp; Δ*ρ* = *ρ*_EBNA1_ *− ρ*_VCA-p18_ *∈* [*−*2, +2] denotes the difference between two Spearman rank correlations; IVW, inverse-variance weighted.

| **Compartment and endpoint** | **Design and unit (*n*)** | **Estimate [95% CI]** | **Two-sided *P*** | **Pooled *q*** |
|---|---|---|---|---|
| *1. Peripheral blood CD19<sup>+</sup> B-cell remodeling (King GSE344578)* |  |  |  |  |
| Costimulatory module (*COSTIM*, 22 genes) | Paired X Plus (18 pairs) | +0.236 [+0.112, +0.360] | 0.000717 | 0.00695 |
| Classical MHC-I triad (*HLA-A/B/C*) | Paired X Plus (18 pairs) | +0.240 [+0.132, +0.348] | 0.000160 | 0.00191 |
| Classical MHC-I triad (*HLA-A/B/C*) | Adjusted X Plus (29 donors) | +0.215 [+0.089, +0.341] | 0.00164 | 0.0147 |
| Classical MHC-I triad (*HLA-A/B/C*) | Acute 6000 (42 donors) | +0.015 [−0.058, +0.087] | 0.688 | 0.774 |
| *2. Blood-to-CSF T-cell border switch and depth-equalized clonality (UCSF and Münster)* |  |  |  |  |
| CD8<sup>+</sup> border minus vascular score | UCSF (16) / Münster (10)<sup>a</sup> | +0.650 / +0.660 | 0.0000305<sup>a</sup> | 0.000446<sup>a</sup> |
| CD4<sup>+</sup> depth-equalized expanded share (≥ 2 cells, pp) | Paired MS/CIS (13 pairs)<sup>b</sup> | +5.44 [+1.15, +9.73] | 0.00220 | 0.0181 |
| CD4<sup>+</sup> depth-equalized Gini clonality index | Paired MS/CIS (13 pairs)<sup>b</sup> | +0.0323 [+0.0017, +0.0629] | 0.00488 | 0.0361 |
| CSF CD4<sup>+</sup> expanded minus singleton program | Within MS/CIS CSF (10 donors) | +0.347 [+0.152, +0.543] | 0.00195 | 0.0163 |
| CD8<sup>+</sup> shared-clonotype CSF minus blood | Within MS/CIS clones (11 donors) | +0.238 [+0.026, +0.451] | 0.0146 | 0.0584 |
| *3. Intrathecal CD4<sup>+</sup> B-helper and myeloid niche (UCSF and Münster)* |  |  |  |  |
| CSF CD4<sup>+</sup> B-helper module (10 genes) | Direct CSF (18 vs. 10 donors) | +0.0599 [+0.0325, +0.0872] | 0.000114 | 0.00144 |
| CD4<sup>+</sup> B-helper compartment interaction | Paired CSF−PB (17 vs. 9 pairs) | +0.0362 [+0.0029, +0.0695] | 0.0440 | 0.138 |
| cDC share within myeloid cells (pp) | Direct CSF (17 vs. 10 donors) | +17.98 [+9.66, +26.29] | 0.0000563 | 0.000795 |
| cDC share within myeloid cells (pp) | Paired CSF−PB (16 vs. 9 pairs) | +15.63 [+8.62, +22.63] | 0.000192 | 0.00222 |
| cDC share among all QC leukocytes (pp) | Direct CSF (17 vs. 10 donors) | +0.10 [−2.07, +2.28] | 0.931 | 0.955 |
| Border macrophages among all QC cells (pp) | Direct CSF (17 vs. 10 donors) | −7.45 [−13.84, −1.07] | 0.00594 | 0.0429 |
| CSF myeloid MHC class II module (8 genes) | Direct CSF (17 vs. 10 donors) | +0.403 [+0.174, +0.633] | 0.00172 | 0.0153 |
| *4. Split-read blood cross-fitting of stimulated TCRβ repertoires (UTHealth GSE250037)* |  |  |  |  |
| Pure-blood reuse bias (PB<sub>eval</sub> − PB<sub>call</sub>, pp) | 3-arm Any EBV−Flu (7 MS) | +0.72 [+0.34, +1.10] | 0.0156 | 0.0584 |
| Held-out top-1% CSF enrichment (pp) | 3-arm Any EBV−Flu (7 MS) | +9.79 [+7.64, +11.94] | 0.0156 | 0.0584 |
| Held-out top-1% CSF enrichment (pp) | 2-arm lysate−Flu (8 MS) | +2.07 [−3.06, +7.20] | 0.477 | 0.614 |
| Held-out 3-arm disease contrast (pp) | MS minus OND (7 vs. 4 donors) | +4.10 [−18.87, +27.07] | 0.439 | 0.596 |
| *5. Population HLA class I viral control and class II serological inversion* |  |  |  |  |
| HLA-A blood EBV-to-MS slope | IVW across 8 pairings<sup>c</sup> | +0.718 to + 1.045 | ≤ 0.00378 | ≤ 0.0290 |
| Class II EBNA1 minus VCA-p18 (Δ*ρ*) | Schmidt S12 (22 class II alleles) | −0.995 [−1.480, −0.510] | 0.000458 | 0.00471 |
| Added EBNA1−ZEBRA variance (Δ*R*<sup>2</sup>) | FinnGen nested fit (39 alleles) | +0.241 (coef. 0.954)<sup>d</sup> | 0.000436<sup>d</sup> | 0.00454<sup>d</sup> |

<sup>a</sup>UCSF 16-pair [+0.556, +0.744] (*P* = 0.0000305, pooled *q* = 0.000446 shown; 12-MS subset *P* = 0.000488); Münster 10 re-called pairs [+0.501, +0.818] (*P* = 0.00195, pooled *q* = 0.0163; +0.710 in 5 MS, +0.609 in 5 IIH) and 6 author-QC pairs +0.788 [+0.547, +1.028] (two-cohort conjunction *P* = 0.0313, original *q* = 0.0500, pooled *q* = 0.104). <sup>b</sup>Within-MS/CIS paired rarefied shifts across 13 MS/CIS TCR pairs (*P* and *q* shown; 11 GEX-linked MS/CIS pairs +5.15 [−0.02, +10.33] pp and +0.0316 [−0.0055, +0.0687]); between-group MS/CIS minus control shifts span zero (13 vs. 5 pairs +4.87 [−1.13, +10.86] pp, *P* = 0.183, and +0.0371 [−0.0210, +0.0951], *P* = 0.213; 11 vs. 4 GEX-linked +3.20 [−3.13, +9.53] pp and +0.0178 [−0.0274, +0.0631]). <sup>c</sup>All 8 pairings positive (*q*<sub>orig</sub> < 0.05); 95% CIs span zero when *HLA-A\*02:01* is omitted; four FinnGen pairings share one MS outcome cohort. <sup>d</sup>Working nested *F*<sub>1,36</sub> = 15.0 (*P* = 0.000436, pooled *q* = 0.00454); one-field allele-family clustered slope 0.954 [+0.063, +1.845] (*P* = 0.0367, original *q* = 0.167, pooled *q* = 0.119); Δ*R*<sup>2</sup> drops to +0.013 without *HLA-DQB1\*06:02*.

## Materials and methods

### Study design and human dataset provenance

All analyses reanalyzed publicly deposited, de-identified human transcriptomic, TCR repertoire, and summary-level genetic datasets (Table 1); no new human participants were recruited and no additional institutional review board approval was required. All 110 primary input files (2.70 GB) were verified against repository byte counts, publisher digests where provided, and local SHA-256 readback fingerprints otherwise (Supplementary Note 2).

### Longitudinal peripheral B-cell transcriptomics

For GSE344578^9^, all 130 Salmon ^48^ quantifications were mapped to 36,519 human genes via GENCODE v32 (King et al., Supplementary Table S7, 70 donors). Visits were classified from timing relative to relapse onset: strict pre-relapse (*−*90 *≤ t <* 0 days; excluding day-0 draw S104 and CIS donor MS008 from primary paired relapsing–remitting MS [RRMS] contrasts), remission, and acute relapse. Allocation between Illumina NovaSeq X Plus and NovaSeq 6000 was audited via Fisher exact tests on strict pre-relapse/remission libraries (*n* = 88), deterministic lowest-ID one-library-per-donor selection (*n* = 34 eligible donors), and exact joint state-pattern permutations.

Rearranged B-cell and T-cell receptor V(D)J gene segments (*IGH*, *IGK*, *IGL*, *TRA*, *TRB*, *TRG*, *TRD*) were omitted from all module gene sets. Primary scores averaged sample-local log_2_(TPM*_i,s,g_* +1) (transcripts per million) across genes *g ∈ M* for donor *i* and state *s ∈ {*0, 1*}*, checked against non-VDJ renormalized TPM, tximport^49^ length-scaled edgeR ^50^ trimmed mean of M-values (TMM) log_2_ counts per million (CPM), and paired limma^51^ moderated *t*-tests. Complete gene lists for *COSTIM* (22 genes), classical *HLA-A/B/C*, extended MHC-I (15 genes), MHC-II (13 genes), atypical/homing (14 genes), and host *LMP1* (500 genes) appear in Supplementary Note 2. Design A tested the 18 same-platform NovaSeq X Plus RRMS pairs via exhaustive two-sided enumeration of all 2^18^ = 262,144 donor sign flips. Design B fit inverse-visit-weighted (*w_i,v_* = 1*/m_i_*, *m_i_* visits) linear models across 29 NovaSeq X Plus RRMS donors (47 libraries) adjusting for age, sex, and therapy class with finite-sample donor-cluster sandwich covariance; Design C fit the analogous model across 42 NovaSeq 6000 acute-relapse/remission donors (77 libraries). Nested five-fold donor-grouped regularized logistic cross-validation compared baseline activation modules with and without *LMP1*.

For single-cell blood B cells (GSE347634 / Zenodo 22806570^9^; 29,595 cells, 36 donors), unique molecular identifier (UMI) counts were aggregated into donor-visit-subset pseudobulks (log_2_[non-VDJ CPM+ 1]) at primary *≥* 10-cell and sensitivity *≥* 1- and *≥* 20-cell floors, pairing each non-naive subset against the donor’s naive B cells alongside the normalized MS single-cell disease relevance score (scDRS^52^).

### Paired blood–CSF single-cell and intrathecal niche models

Paired peripheral blood (PB) and CSF droplet single-cell RNA-sequencing (scRNA-seq) matrices from UCSF (GSE133028^18^; 34 5*^′^* gene-expression [GEX] libraries across 16 paired donors: 10 RRMS, 2 CIS, 3 healthy controls, 1 uveitis control, excluding four 3*^′^* libraries and resolving duplicate peripheral blood mononuclear cell [PBMC] library GSM5264669) and Münster (GSE138266^19^; 22 GRCh38 libraries across 6 treatment-naive MS and 6 idiopathic intracranial hypertension [IIH] donors re-called under uniform quality-control [QC] filters of *≥* 500 UMIs, *≥* 200 genes, and *≤* 20% mitochondrial UMIs, plus the 65,326-cell author-annotated object), plus index-sorted CD3^+^CD20*^−^* FLASH-seq cells from Baier et al. ^41^ (GSE346009; 3 MS/CIS pairs), were assigned compartment-blindly to T, natural killer (NK), B, antibody-secreting cell (ASC), and myeloid lineages (Supplementary Note 1) and summed into donor-compartment-lineage pseudobulks *Z_i,c,ℓ,g_* = ln(1 + 10^4^ Σ*_k_U_i,c,k,g_*/Σ*_h,k_U_i,c,k,h_*) (*≥* 10 cells; *≥* 3 in FLASH-seq).

T-cell border-versus-vascular shift per donor *i* and lineage *ℓ ∈ {*CD4, CD8*}* was Δ*S_i,ℓ_* = (*Z̅_i,_*_CSF_*_,ℓ,B_− Z̅_i,_*_CSF_*_,ℓ,V_*) *−* (*Z̅_i,_*_PB_*_,ℓ,B_ − Z̅_i,_*_PB_*_,ℓ,V_*) across the 18-gene border panel *B* (*GZMK* –*NKG7*) and 10-gene vascular panel *V* (*GZMB* –*CCR7*; Supplementary Note 2). In UCSF GSE291328^23^ (55,772 paired TRA/TRB cells, 18 donors; 42,176 unique-specimen 16-mer matches to 5*^′^* GEX), clonal Gini index and expanded-cell share (*≥* 2 cells) were averaged over *R* = 256 equal-depth subsamples without replacement of size *m_i,ℓ_*= min(*n_i,_*_CSF*,ℓ*_*, n_i,_*_PB*,ℓ*_). Equal-clone-weighted shared-clonotype shifts averaged CSF minus blood differences across identical paired *αβ* clonotypes in both compartments, checked against cell-count-matched and UMI-thinned controls. Within MS/CIS CSF, expanded minus singleton CD4^+^ pseudobulks were compared on border-minus-vascular score, *GZMK*, and an 11-gene cytotoxic panel (Supplementary Note 2).

Intrathecal niche contrasts across UCSF and Münster scored the 10-gene CD4^+^ B-helper module, *ICOS* ^+^*PDCD1* ^+^ co-detection, 8-gene myeloid MHC class II expression, and mutually exclusive myeloid sublineages (*≥* 0.15 log-expression margins: *CLEC9A*/*CD1C* cDCs, *TREM2* /*APOE* /*C1QA* border macrophages, *FCN1* /*S100A8* monocytes) on within-myeloid and all-QC-leukocyte denominators, combined via effective-sample-size weights *w_h_ ∝ n_h,_*_1_*n_h,_*_0_*/*(*n_h,_*_1_ + *n_h,_*_0_) and exact stratified label permutations.

### Split-read TCR cross-fitting and public TCR audit

In UTHealth GSE250037^20^ (107 MiXCR^53^ libraries; 8 MS and 4 other neurological disease [OND] paired CSF/PB donors stimulated 6 days with autologous EBV-transformed lymphoblastoid cell lines [LCLs], EBV lysate, or influenza), productive TCR*β* clonotypes were defined by exact *TRBV* plus amino-acid complementarity-determining region 3 (CDR3*β*). Each donor’s ex vivo blood read vector *C_i,_*_PB*,τ*_ was partitioned across *b* = 1*, …,* 64 draws via 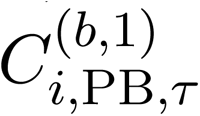 ∼ Binomial(*C_i,_*_PB*,τ*_, 0.5) and 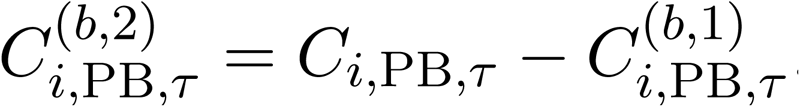. Clonotypes were called responsive on one half (PB_call_: stimulated reads *≥* 2, *f̂_A_ ≥* 5*f̂*_PB,call_, competitive *≥* 3*×* opposing-arm specificity) and evaluated on held-out reads from the same blood specimen (PB_eval_) against ex vivo CSF among top-1% clones, averaging symmetrically across orientations while tracking PB_eval_ *−* PB_call_ as a pure-blood bias diagnostic.

For public TCR screening, 110,547 human specificity records from VDJdb^42^, McPAS-TCR^43^, IEDB^44^, Schneider-Hohendorf et al. ^21^, and Thomas et al. ^11^ were filtered to Tier-1 multimer- or clone-verified entries excluding Hayashi et al.^23^ discovery records, yielding 5,284 exact-*TRBV* sequences (5,271 viral including 1,348 EBV; 13 autoantigen). Exact *TRBV* +CDR3*β* hits in UCSF GSE291328 were cross-checked against four-digit donor HLA genotypes (Hayashi et al., Supplementary Data MOESM3).

### Population HLA regressions and serological inversion

Classical two-field HLA class I (*HLA-A/B/C*) and class II (*HLA-DRB1/DQA1/DQB1/DPA1/DPB1*) log-odds and standard errors (SE *≤* 1) were harmonized across Schmidt et al.^6^ (Supplementary Data S7 blood EBV read positivity in UK Biobank [*N* = 360,764] and All of Us [*N* = 184,948]; UK Biobank blood human herpesvirus 7 [HHV-7] DNA-read positivity [*N* = 361,266]; Supplementary Data S12 EBV multiplex IgG [*N* = 7,560–8,285, 40 alleles]), Nyeo et al. ^7^ (persistent blood EBV DNAemia), FinnGen Release 12 MS endpoint G6_MS summary statistics from the FinnGen public results portal (cohort design^45^; HLA imputation pipeline ^46^), and Butler-Laporte et al. ^47^ UK Biobank whole-exome sequencing (WES) MS/demyelinating disease. Inverse-variance weighted (IVW; 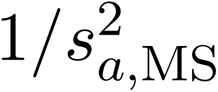) slopes *β̂_a,_*_MS_ = *α_c_*_(*a*)_ +[*b*_I_ +*δ* I(*a ∈ A*_II_)]*β̂_a,_*_EBV_ +*ε_a_* used one-field allele-family cluster-robust covariance, checked against Deming bootstrap, merged *DR/DQ* linkage disequilibrium (LD)-block clustering, and *HLA-A*02:01* deletion. Within Schmidt et al. S12 (18 class I, 22 class II alleles), Spearman correlations *ρ*(*β̂*_EBV_*, β̂_k_*) and Δ*ρ* = *ρ*_EBNA1_ *− ρ*_VCA-p18_ *∈* [*−*2, +2] used a delete-one-allele-family jackknife (*t*_17_ across 18 class II families) alongside HHV-7 blood DNA controls. Nested 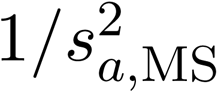 weighted FinnGen models tested in-sample Δ*R*^2^ from adding *β̂*_EBNA1_ *− β̂*_ZEBRA_ across 39 imputed alleles.

### Statistical analysis

All tests were two-sided. Clinical contrasts operated at the independent donor level (exact sign-flip permutations for paired tests; exact Wilcoxon or cohort-stratified label permutations for case–control tests). Population HLA regressions used two-field alleles as observations with one-field allele-family clustered covariance; the nested *F*_1,36_ test on FinnGen Δ*R*^2^ is reported as a working independent-allele diagnostic alongside clustered slopes and leave-one-out checks. Benjamini–Hochberg false-discovery-rate (FDR) *q* values ^54^ were computed within prespecified families (family *q*) and jointly across all 833 eligible finite tests in the 853-row ledger (pooled *q*; 136 tests at pooled *q <* 0.05). Separate exploratory screens (821 and 1,036 single-cell B-cell tests; 1,008 repertoire contrasts) received dedicated FDR control.

## Results

### Pre-relapse blood B cells upregulate costimulation and classical MHC class I

To identify peripheral immune changes preceding clinical flares, we first audited sequencing-instrument balance in the CLIMB CD19^+^ B-cell bulk RNA-seq cohort ^9^ (Table 1). Clinical states segregated sharply between Illumina instruments: nearly all pre-relapse libraries ran on NovaSeq X Plus, remission split across platforms, and nearly all acute-relapse libraries ran on NovaSeq 6000 (Fig. 1B; Supplementary Fig. 1, A and B). Strict pre-relapse draws (1–90 days before onset, excluding one day-zero onset sample) had 12.8-fold higher odds of running on NovaSeq X Plus than remission draws, with a consistent direction in single-visit-per-donor checks (Supplementary Fig. 1B; Supplementary Table 1). Because the 18 relapsing–remitting MS (RRMS) donors with paired NovaSeq X Plus pre-relapse and remission visits did not overlap the NovaSeq 6000 acute-relapse arm, valid longitudinal contrasts required holding the sequencing platform fixed.

Restricting primary longitudinal testing to these 18 within-donor NovaSeq X Plus RRMS pairs isolated a focused pre-relapse shift in costimulatory, survival, and classical class I transcripts (Fig. 1, C and D; Table 2). For these pairs, exact paired permutation tests evaluate within-donor shifts, while pooled *q* values adjust jointly across all 833 prespecified tests (full intervals and family *q* values in Table 2 and Supplementary Tables). Ahead of relapse, our curated 22-gene costimulatory and survival module (*COSTIM*; Supplementary Note 2) rose in 16 of 18 donors (mean shift +0.236 log_2_[TPM + 1], pooled *q* = 0.00695). Classical MHC class I heavy chains (*HLA-A*, *HLA-B*, *HLA-C*) increased in parallel (+0.240, pooled *q* = 0.00191). This class I shift persisted when adding 11 unpaired NovaSeq X Plus RRMS donors (*n* = 29 total) after donor-weighted adjustment for age, sex, and disease-modifying therapy (Fig. 1D; Table 2). Both module shifts remained concordant after removing hypervariable B-cell receptor V(D)J transcripts and under length-adjusted edgeR TMM normalization (Supplementary Fig. 1C; Supplementary Table 1).

Gene-level testing pinpointed six surface costimulatory, survival, and heavy-chain genes driving this pre-relapse program (Fig. 1D; Supplementary Table 1). All three classical heavy chains (*HLA-A*, *HLA-B*, *HLA-C*) rose alongside anti-apoptotic *BCL2A1*. Among the six highlighted genes, *ICOSLG* (+0.765, genome-wide moderated *t*-test *q* = 0.0180) and *CD83* (+1.225) showed the largest transcript increases. By contrast, intracellular peptide-loading and trimming (*TAP1/2*, *TAPBP*, *ERAP1/2*) and immunoproteasome (*PSMB8/9/10*) modules showed no detectable induction, and the MHC class II minus class I transcriptional balance remained near zero (Supplementary Table 1). In the separate NovaSeq 6000 acute-relapse arm, the classical *HLA-A/B/C* shift was near zero (+0.015; Table 2), and platform separation precludes direct within-donor tracking across both arms.

To map these programs onto specific B-cell subsets, we analyzed single blood B cells from 36 CLIMB donors ^9^ against each donor’s naive B cells (Fig. 1E; Table 1). Two author-annotated memory subsets—CD11c-high activated memory B cells and CD11c^+^ atypical B cells—diverged cleanly. CD11c-high activated memory cells carried the strongest costimulatory program (*COSTIM* +1.378 vs. naive), led by *CD80*, *CD70*, *EBI3*, and *CD86*. Conversely, atypical B cells carried the highest MS single-cell disease relevance score ^52^ (scDRS, quantifying enrichment for MS-associated genes: +1.235 vs. naive; both pooled *q <* 10*^−^*^14^; Supplementary Table 2) alongside elevated *TBX21* and *CXCR3*. Within-subset pre-relapse contrasts showed no FDR-significant shifts (Supplementary Fig. 1D), and adding the published host *LMP1* signature did not improve nested held-out donor visit classification beyond baseline activation markers (AUROC 0.586 vs. 0.600; Supplementary Fig. 1E). Pre-relapse blood B cells thus upregulate surface costimulatory and classical class I transcripts without detectable induction of measured peptide-processing modules, separating costimulation (CD11c-high memory) from MS genetic enrichment (atypical B cells).

### CSF T cells share a border-surveillance shift while MS/CIS expands CD4^+^ clones

We next tracked immune remodeling across the blood–CSF border, asking which T-cell changes reflect general CSF trafficking across diagnoses versus MS-specific clonal expansion. We analyzed paired CSF and blood single-cell transcriptomes across three cohorts (Table 1): UCSF^18^ (12 MS/CIS and four control pairs), Münster ^19^ (five treatment-naive MS and five idiopathic intracranial hypertension [IIH] uniformly reprocessed pairs, plus overlapping author-QC pairs), and full-length single-cell RNA-seq (FLASH-seq) from Baier et al. ^41^ (three CD4^+^ and one CD8^+^ MS/CIS pairs providing directional full-length validation). In each donor’s pooled CD4^+^ or CD8^+^ profile, we computed a border-minus-vascular score subtracting mean expression of a 10-gene vascular cytolytic and egress panel (led by *GZMB*, *PRF1*, *CX3CR1*, and *CCR7*) from an 18-gene border-surveillance panel (led by *GZMK*, *CXCR6*, *PDCD1*, and *ITGA4*; full gene lists in Supplementary Note 2).

Every evaluable donor pair in both discovery cohorts had higher border-minus-vascular scores in CSF than in paired blood across both T-cell lineages (Fig. 2, A and B; Table 2). All 16 UCSF pairs increased in CD8^+^ (+0.650, exact *P* = 0.0000305) and CD4^+^ (+0.318) T cells. All 10 Münster pairs shifted by matching magnitudes (+0.660 in CD8^+^ T cells), with directional support in author-QC and Baier full-length pairs (Table 2). Paired CSF-minus-blood shifts were similar between MS/CIS and non-MS controls in both cohorts (Supplementary Fig. 2A; Supplementary Table 3). Relative to paired blood, CSF T cells elevated *GZMK*, *CXCR6*, *PDCD1*, and *ITGA4* while lowering cytolytic transcripts (*GZMB*, *PRF1*, *FGFBP2*, *CX3CR1*); among vascular genes, only *S1PR1* rose modestly in summed profiles (Fig. 2C). Linking UCSF transcriptomes to paired single-cell *αβ* TCRs^23^, CD8^+^ T cells sharing an identical clonotype across blood and CSF still showed higher border-surveillance scores in CSF across 11 MS/CIS donors (+0.238, pooled *q* = 0.0584), persisting after matching per-clone cell counts and UMI depth (Fig. 2D; Supplementary Fig. 2B).

**Figure 2.**
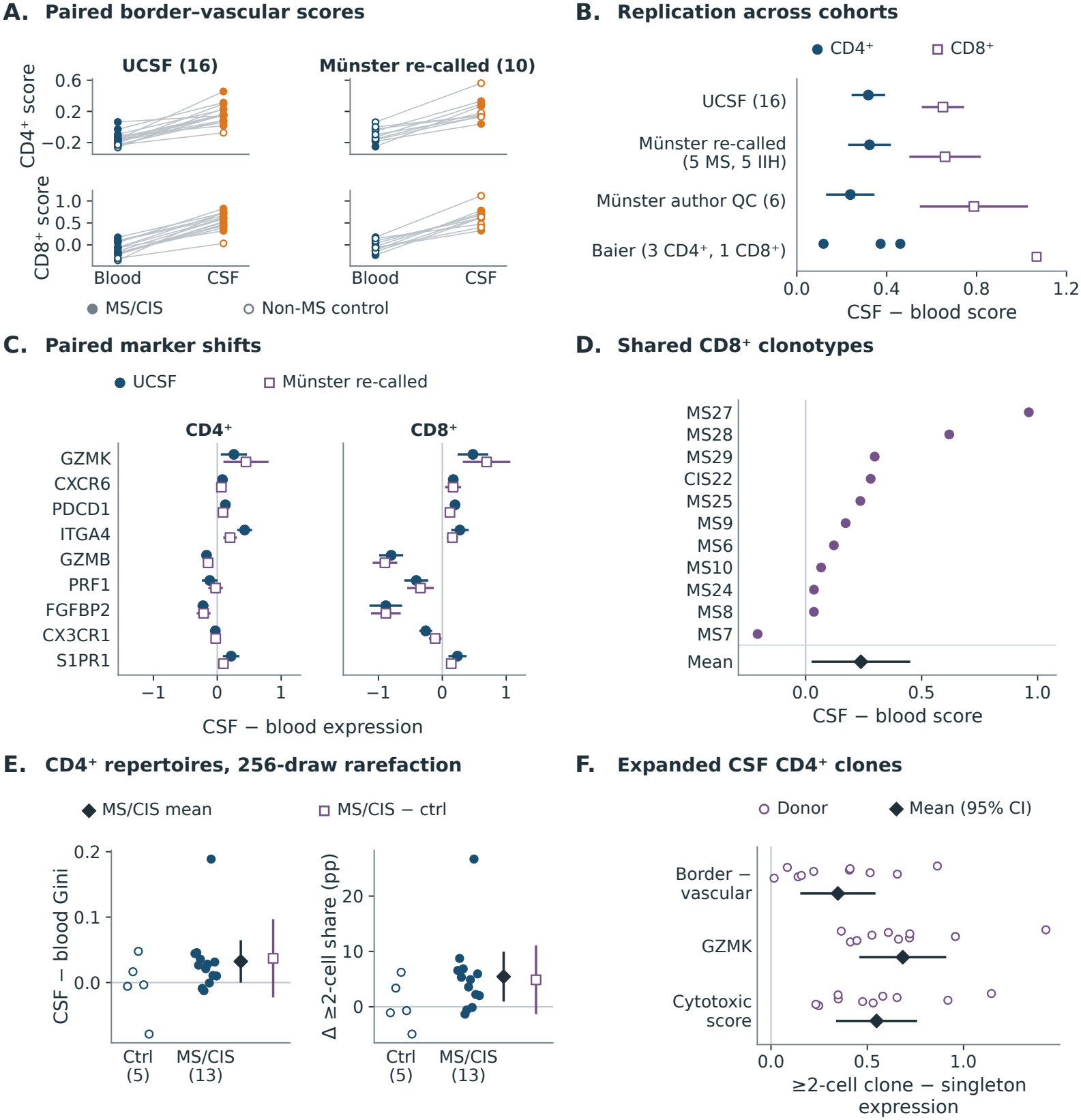
CSF T cells show a consistent border-surveillance shift across diagnoses, whereas MS/CIS CSF expands cytotoxic CD4^+^ clones relative to paired blood. **A.** Donor-paired blood-to-CSF trajectories of the 18-gene border-surveillance minus 10-gene vascular-egress score in CD4^+^ (top) and CD8^+^ (bottom) T cells across all 16 UCSF pairs (left) and all 10 re-called Münster pairs (5 MS, filled; 5 IIH controls, open; right). **B.** Cross-cohort replication of paired CSF minus blood border-minus-vascular shifts in CD4^+^ (filled circles) and CD8^+^ (open squares) T cells across UCSF (*n* = 16), Münster re-called (*n* = 10), the overlapping Münster author-QC sensitivity subset (*n* = 6), and Baier FLASH-seq individual donor pairs (3 CD4^+^, 1 CD8^+^). **C.** Paired CSF minus blood pseudobulk shifts for representative border-surveillance (*GZMK*, *CXCR6*, *PDCD1*, *ITGA4*) and vascular cytolytic/egress (*GZMB*, *PRF1*, *FGFBP2*, *CX3CR1*, *S1PR1*) transcripts across UCSF and Münster. **D.** Within-clonotype CSF minus blood border-minus-vascular shifts across CD8^+^ T cells sharing an identical *αβ* clonotype between blood and CSF in 11 UCSF MS/CIS donors (+0.238 [+0.026, +0.451], *P* = 0.0146, pooled *q* = 0.0584). **E.** Depth-equalized (256 equal-size subsamples) paired CSF minus blood CD4^+^ Gini clonality index (left) and *≥* 2-cell expanded-cell share (right) in UCSF control (*n* = 5) and MS/CIS (*n* = 13) scTCR pairs, showing significant within-MS/CIS intrathecal expansion (filled diamonds; Gini +0.0323, pooled *q* = 0.0361; expanded share +5.44 pp, pooled *q* = 0.0181) alongside inconclusive between-group contrasts (open squares; Gini +0.0371, *P* = 0.213; expanded share +4.87 pp, *P* = 0.183). **F.** Within-CSF expression differences between clonally expanded (*≥* 2 cells) and singleton (1 cell) CD4^+^ T cells across 10 UCSF MS/CIS donors for border-minus-vascular score (+0.347, pooled *q* = 0.0163), *GZMK* (+0.684), and the 11-gene cytotoxic module (+0.548).

Peripheral blood captured far more sequenced T cells than paired CSF (Supplementary Table 3), severely distorting unadjusted clonality. At raw cell counts, CSF-minus-blood CD8^+^ expanded-cell share (clones with *≥* 2 cells) appeared negative (*−*7.20 percentage points across 13 MS/CIS donors). Repeated equal-depth random subsampling eliminated this depth artifact (+0.36 percentage points; Supplementary Fig. 2C). After depth equalization in these MS/CIS pairs, CD4^+^ T cells showed higher clonal concentration in CSF than in paired blood (Fig. 2E; Table 2): expanded-cell share rose by +5.44 percentage points (pooled *q* = 0.0181) alongside the Gini clonality index (0 = uniform, 1 = single-clone dominance; +0.0323, pooled *q* = 0.0361), whereas between-group contrasts against the five control pairs carried wide intervals spanning zero. Across the 10 MS/CIS donors with both expanded and unexpanded CSF CD4^+^ cells, expanded clones expressed higher border-surveillance (+0.347, pooled *q* = 0.0163), *GZMK*, and cytotoxic scores than unexpanded single-cell clones from the same lumbar puncture (Fig. 2F; Table 2). Thus, CSF T cells adopt a shared *GZMK* /*CXCR6* surveillance state across diagnoses, whereas equal-depth sampling isolates intrathecal CD4^+^ clonal expansion and cytotoxic activation within MS/CIS CSF.

### MS/CIS CSF enriches CD4^+^ B-helper and MHC class II-high myeloid niches

Because pre-relapse blood B cells upregulated *ICOSLG* while baseline CSF T-cell shifts crossed diagnoses, we tested whether MS/CIS CSF elevates transcription of the cognate B-cell-helping receptor *ICOS* on CD4^+^ T cells alongside local antigen-presenting myeloid remodeling. We compared CSF CD4^+^ B-helper expression and myeloid composition across UCSF and all six MS and six IIH Münster donors with available CSF profiles (28 donors total, including two unpaired Münster CSF samples; Fig. 3; Tables 1 and 2).

**Figure 3.**
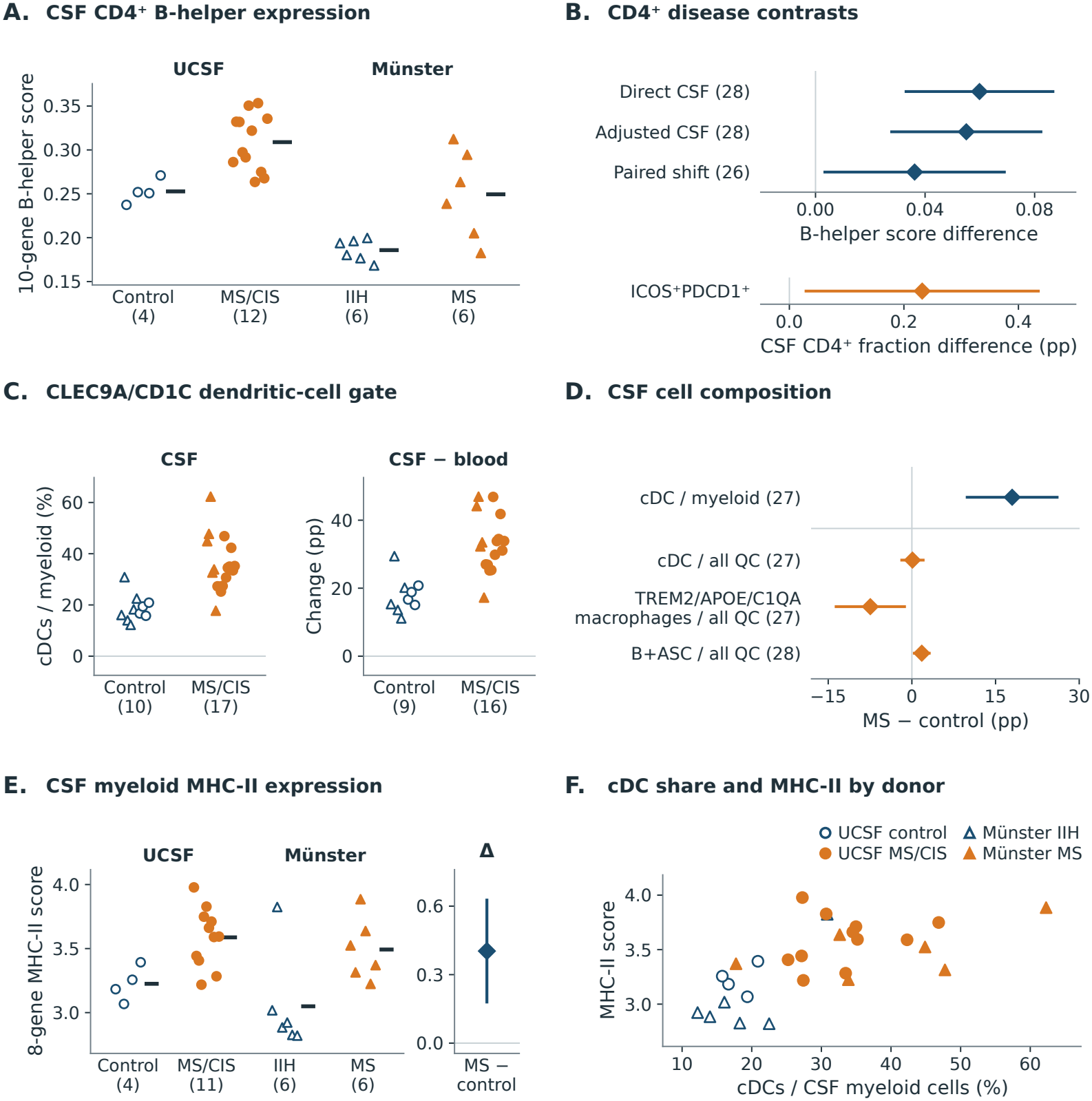
MS/CIS cerebrospinal fluid enriches a CD4^+^ B-helper and MHC class II-high myeloid niche amid lower border-macrophage proportions. **A.** Donor-level CSF CD4^+^ expression of the 10-gene B-helper module (*ICOS*, *PDCD1*, *CXCL13*, *TIGIT*, *MAF*, *SH2D1A*, *IL21*, *CD40LG*, *CTLA4*, *TOX*) across UCSF (4 control, 12 MS/CIS) and Münster (6 IIH, 6 MS) cohorts; horizontal bars denote group means. **B.** Cohort-stratified MS/CIS minus control contrasts and 95% confidence intervals for direct CSF CD4^+^ B-helper expression (*n* = 28, +0.0599, *P* = 0.000114, pooled *q* = 0.00144), log-cell-count and log-UMI adjusted CSF expression (+0.0551), paired CSF minus blood interaction (*n* = 26, +0.0362, *P* = 0.0440, pooled *q* = 0.138), and CSF CD4^+^ *ICOS* ^+^*PDCD1* ^+^ co-detection (+0.232 pp). **C.** Share of *CLEC9A*/*CD1C* conventional dendritic cells (cDCs) within marker-defined myeloid cells (*≥* 10 myeloid cells) in direct CSF (17 MS/CIS vs. 10 controls; stratified Δ = +17.98 pp, pooled *q* = 0.000795) and paired CSF minus blood (16 vs. 9 pairs; +15.63 [+8.62, +22.63] pp, pooled *q* = 0.00222). **D.** Dual-denominator comparison contrasting within-myeloid cDC enrichment (17 MS/CIS vs. 10 controls) against proportions across all quality-controlled CSF leukocytes, showing unchanged total leukocyte cDC share (+0.10 [*−*2.07, +2.28] pp, *P* = 0.931), lower *TREM2* /*APOE* /*C1QA* border-macrophage share (*−*7.45 pp, *P* = 0.00594, pooled *q* = 0.0429), and higher B-cell plus antibody-secreting cell (ASC) share across all 28 donors (18 vs. 10, +1.78 pp, *P* = 0.0146, pooled *q* = 0.0584). **E.** Direct CSF myeloid 8-gene MHC class II expression (*CIITA*, *HLA-DRA/DRB1/DQA1/DQB1/DPA1/DPB1*, *CD74*) across UCSF and Münster (17 MS/CIS vs. 10 controls; stratified Δ = +0.403, *P* = 0.00172, pooled *q* = 0.0153). **F.** Descriptive joint distribution of within-myeloid cDC fraction and pooled CSF myeloid MHC class II RNA score across all 27 evaluable CSF donors.

In sampled CSF, MS/CIS CD4^+^ T cells elevated our prespecified 10-gene B-helper module, which combines extrafollicular peripheral helper T-cell markers (*ICOS*, *PDCD1*, *CXCL13*, *IL21*, *MAF* ^55^) with *TIGIT*, *SH2D1A*, *CD40LG*, *CTLA4*, and *TOX*. Expression increased concordantly in UCSF and Münster (cohort-stratified log-expression excess +0.0599, *P* = 0.000114, pooled *q* = 0.00144; Fig. 3, A and B; Table 2). This shift persisted after adjusting for cell count and sequencing depth and accompanied higher single-cell *ICOS* ^+^*PDCD1* ^+^ co-detection (Fig. 3B). B-cell plus antibody-secreting cell (ASC) share among all CSF leukocytes (+1.78 percentage points) and the paired CSF-versus-blood B-helper excess in MS/CIS moved in the same direction (Fig. 3, B and D; Table 2).

Concurrently, the intrathecal myeloid compartment remodeled across both cohorts (17 MS/CIS and 10 controls with *≥* 10 CSF myeloid cells; Fig. 3, C–F; Table 2). Because myeloid subset fractions sum to one, we evaluated dendritic cells (*CLEC9A*/*CD1C*) and CNS border macrophages (*TREM2* /*APOE* /*C1QA*) both within myeloid cells and across all CSF leukocytes. Within myeloid cells, conventional dendritic-cell (cDC) share rose in MS/CIS by +17.98 percentage points (pooled *q* = 0.000795), with a matching paired CSF-minus-blood increase (Fig. 3C). Across all CSF leukocytes, however, cDC share stayed flat (+0.10 percentage points), while border-macrophage share declined both within myeloid cells and across all CSF leukocytes (*−*7.45 percentage points, pooled *q* = 0.0429; Fig. 3D; Table 2). In parallel, pooled CSF myeloid MHC class II expression rose in MS/CIS (+0.403, pooled *q* = 0.0153; Fig. 3, E and F). MS/CIS CSF thus pairs *ICOS* /*PDCD1* /*CXCL13* B-helper CD4^+^ T cells with higher myeloid MHC class II expression, higher within-myeloid cDC representation, and lower border-macrophage proportions.

### Split-read cross-fitting and public panels bound CSF EBV TCR enrichment

Bulk blood-referenced TCR screens report large enrichments of LCL-reactive clones among top-1% MS CSF clonotypes ^20^, whereas single-cell studies verify EBV specificity in discrete clones^23^. To test how baseline read reuse and stimulation design shape enrichment, we reanalyzed the UTHealth bulk TCR*β* cohort ^20^ (Table 1; Supplementary Fig. 2D). Eight newly diagnosed RRMS patients and four other neurological disease (OND) controls contributed paired ex vivo CSF, blood mononuclear cells (PBMCs), and six-day stimulated PBMC cultures. Cultures used autologous EBV-transformed lymphoblastoid cell lines (LCLs, presenting both viral and altered B-cell self-peptides), soluble EBV viral lysate (exogenous viral proteins), or influenza. Seven MS donors completed all three arms, while one donor lacking an LCL library entered two-arm lysate-versus-influenza testing.

Standard culture-referenced workflows call a clonotype antigen-responsive when its stimulated frequency reaches at least fivefold its ex vivo blood frequency (*f̂*_PB_), then subtract that same *f̂*_PB_ from CSF frequency. Selecting on low *f̂*_PB_ preferentially picks clones randomly undercounted in blood, inflating CSF enrichment via regression to the mean. To eliminate read reuse, we split each donor’s ex vivo blood reads 50:50 at random into a selection half (PB_call_) and a held-out evaluation half (PB_eval_), averaged across 64 splits and both orientations (Fig. 4A; Materials and methods). Competitive calling further required at least threefold specificity over the opposing antigen arm. Comparing the two blood halves (PB_eval_ *−* PB_call_) directly measures selection bias. When pooling both EBV arms (LCL and lysate) against one influenza arm, this pure-blood bias was positive in all seven three-arm MS donors (+0.72 percentage points, exact *P* = 0.0156; Fig. 4B; Table 2). Two EBV arms offer twice as many chances to pick randomly undercounted blood clones.

**Figure 4.**
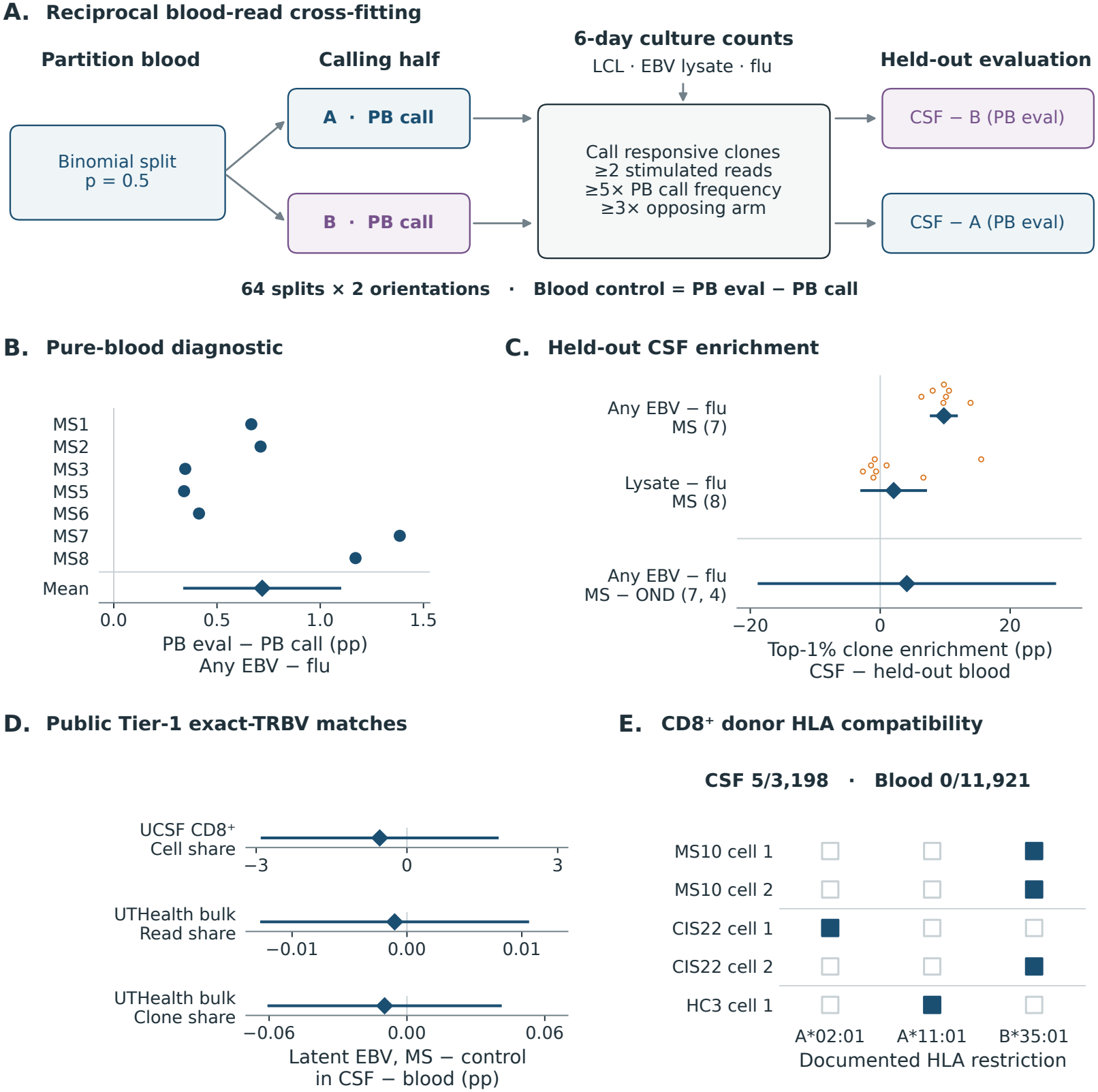
Reciprocal blood split-read cross-fitting and 4-digit donor HLA restriction bound bulk and single-cell EBV TCR enrichment in CSF. **A.** Reciprocal binomial split-read cross-fitting workflow (*p* = 0.5 across 64 splits *×* 2 orientations) separating the peripheral blood read half used to call 6-day culture-expanded clonotypes (PB_call_) from held-out reads from the same blood specimen (PB_eval_) used to evaluate CSF enrichment and pure-blood selection bias. **B.** Pure-blood diagnostic contrast (PB_eval_ *−* PB_call_) for pooled Any EBV (LCL plus EBV lysate) minus influenza across all 7 three-arm MS donors, demonstrating systematic positive regression-to-the-mean bias in 7 of 7 donors (+0.72 [+0.34, +1.10] pp, exact *P* = 0.0156). **C.** Cross-fitted top-1% CSF clone enrichment relative to held-out blood (CSF *−* PB_eval_) comparing three-arm Any EBV minus influenza in MS (*n* = 7, +9.79 [+7.64, +11.94] pp, *P* = 0.0156, pooled *q* = 0.0584), two-arm EBV lysate minus influenza without LCL (*n* = 8, +2.07 [*−*3.06, +7.20] pp, *P* = 0.477), and the between-group MS minus OND three-arm contrast (7 vs. 4 donors, +4.10 [*−*18.87, +27.07] pp, *P* = 0.439). **D.** MS/CIS minus control differences in paired CSF minus blood latent EBV TCR abundance and clone breadth matched against the non-circular Tier-1 exact-*TRBV* public reference (1,348 EBV of 5,284 sequences) across UCSF scTCR-seq and UTHealth bulk repertoires. **E.** Four-digit donor HLA class I compatibility across all 5 Tier-1 exact-*TRBV* EBV-matched CSF CD8^+^ cells in UCSF scTCR-seq (5 of 3,198 CSF CD8^+^ cells versus 0 of 11,921 blood CD8^+^ cells across 2 MS10, 2 CIS22, and 1 healthy control HC3 cell; filled squares mark donor carriage of a documented restricting allele).

Evaluated on held-out blood reads (PB_eval_) relative to the top-1% of blood clonotypes, top-1% CSF enrichment for combined EBV-stimulated arms (maximum across LCL and lysate) minus influenza in the seven three-arm MS donors was +9.79 percentage points (pooled *q* = 0.0584; Fig. 4C; Table 2), and nearly identical without the competitive filter (Supplementary Table 4). Enrichment for soluble EBV lysate minus influenza across all eight MS donors was smaller (+2.07 percentage points). Both the direct LCL-minus-lysate contrast (+4.84 percentage points) and the MS-versus-OND contrast (+4.10 percentage points; *n* = 7 vs. 4) spanned zero (Fig. 4C; Table 2; Supplementary Fig. 2E).

We next screened UCSF paired single-cell TCRs across 18 four-digit HLA-typed donors^23^ and UTHealth bulk repertoires against a non-circular public receptor panel (Table 1; Fig. 4, D and E). This panel compiled multimer- or clone-verified TCR*β* sequences matching both V-gene segment (*TRBV*) and CDR3*β* across VDJdb, McPAS-TCR, IEDB, Schneider-Hohendorf et al., and Thomas et al., excluding Hayashi discovery entries to avoid circularity ^11;21;42–44^. Verified public latent EBV matches showed no detectable MS/CIS-versus-control CSF excess in either UCSF CD8^+^ T cells or UTHealth bulk repertoires (Fig. 4D; Supplementary Table 4). Across UCSF CD8^+^ T cells, verified public EBV sequences matched 5 of 3,198 CSF cells (0.156%; two MS/CIS donors and one healthy control) and 0 of 11,921 blood cells. In all five CSF cells, the donor carried the HLA class I allele required to present that EBV peptide (Fig. 4E). Curated reference databases thus recover donor-HLA-compatible public matches while accounting for *<* 0.2% of CSF CD8^+^ T cells across diagnoses.

### HLA class I viral control diverges from class II serological inversion

Finally, to connect these cellular checkpoints back to inherited MS susceptibility, we tested whether population-level HLA class I viral containment diverges from class II antibody patterns (Fig. 5; Table 2; Supplementary Table 5). Treating each classical four-digit (two-field) HLA allele as an observation, we regressed MS risk log-odds on blood EBV DNA log-odds across eight biobank pairings (Table 1). Disease outcomes came from FinnGen R12^45;46^ and UK Biobank WES MS/demyelinating disease ^47^, paired against blood EBV DNA associations from UK Biobank and All of Us ^6;7^.

**Figure 5.**
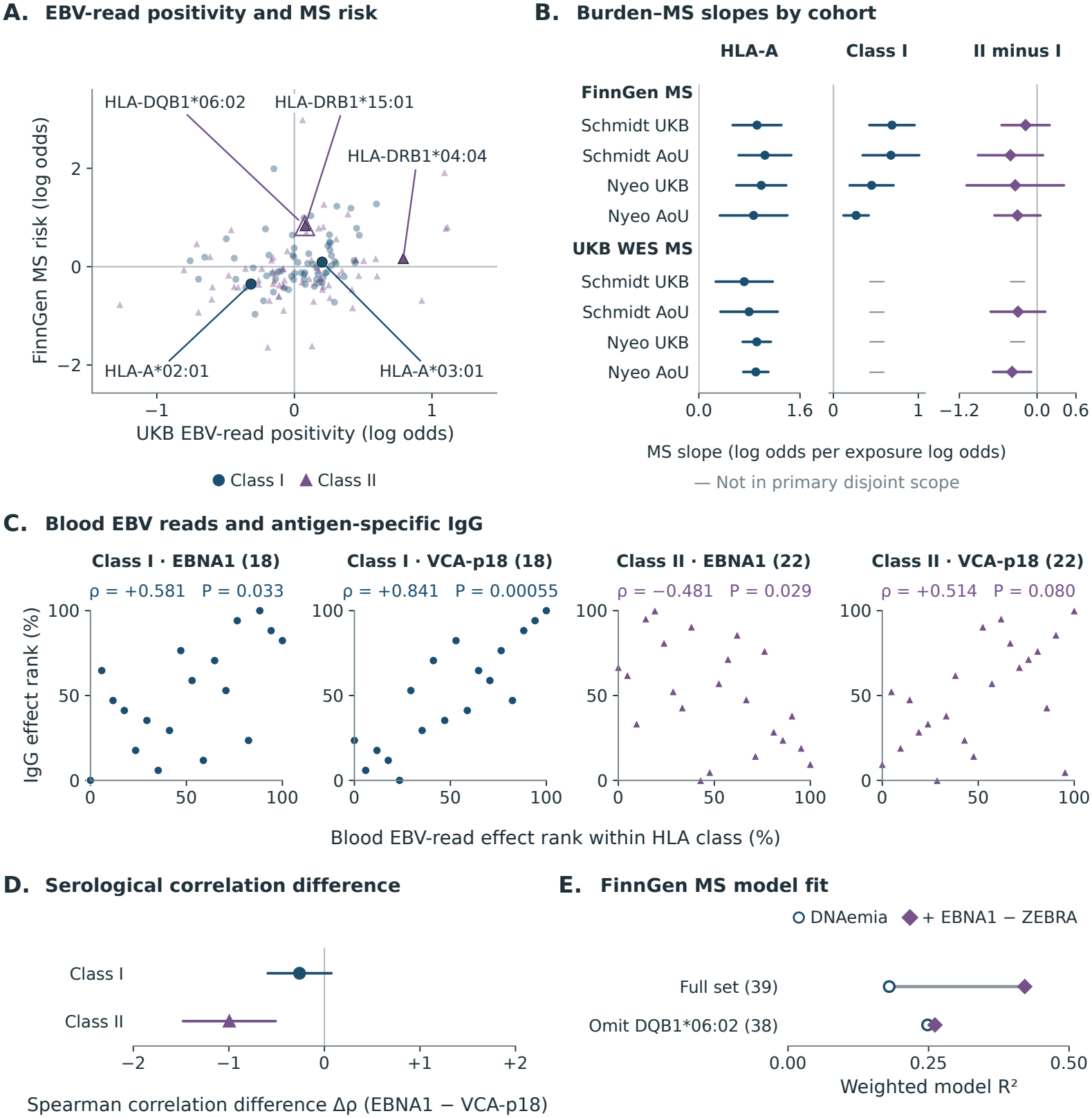
HLA class I viral-load coupling and class II EBNA1-versus-capsid serological inversion partition EBV and MS genetics. **A.** Allele-level associations between UK Biobank blood EBV-read positivity ^6^ and FinnGen R12 MS susceptibility across 139 classical two-field alleles (both SE *≤* 1; class I, filled navy circles; class II, purple triangles), highlighting protective *HLA-A*02:01*, risk *HLA-A*03:01*, high-DNAemia *HLA-DRB1*04:04*, and the primary MS risk alleles *HLA-DRB1*15:01* and *HLA-DQB1*06:02*. **B.** Inverse-variance weighted MS-on-EBV slopes and one-field allele-family clustered 95% confidence intervals across exposure studies and MS cohorts for *HLA-A* (all 8 of 8 positive, +0.718 to +1.045, all pooled *q ≤* 0.0290), FinnGen class I (+0.267 to +0.690), and primary class II minus class I interactions (all 6 of 6 negative, *−*0.411 to *−*0.178). Note that the four FinnGen rows share one MS outcome cohort, the four UKB WES rows share one disease outcome, and UKB–UKB rows can overlap participants. **C.** Within-class percentile-rank scatterplots comparing UK Biobank blood EBV-read effects against serum IgG antibody effects ^6^ across the 18 class I and 22 class II serology-assayed alleles for latent EBNA1 and lytic capsid VCA-p18, showing concordant positive coupling in class I (*ρ* = +0.581 and +0.841) versus opposite-sign inversion in class II (*ρ* = *−*0.481 and +0.514). **D.** Paired Spearman rank-correlation difference Δ*ρ* = *ρ*_EBNA1_ *− ρ*_VCA-p18_ plotted across its full [*−*2, +2] range with delete-one-allele-family jackknife 95% confidence intervals for class I (*−*0.260 [*−*0.593, +0.073]) and class II (*−*0.995 [*−*1.480*, −*0.510], *P* = 0.000458, pooled *q* = 0.00471). **E.** In-sample weighted variance explained (*R*^2^) in FinnGen R12 MS log-odds across 39 serology-matched alleles comparing blood EBV DNAemia alone (open circles) versus adding latent-minus-lytic *EBNA1 −ZEBRA* serological skew (filled diamonds) in the complete allele set (Δ*R*^2^ = +0.241) and after omitting *HLA-DQB1*06:02* (Δ*R*^2^ = +0.013).

Within *HLA-A*, alleles linked to lower blood EBV DNA consistently tracked lower MS risk across all eight pairings (slopes +0.718 to +1.045, all pooled *q ≤* 0.0290; Fig. 5B; Table 2). In the non-overlapping UK Biobank EBV-to-FinnGen MS pairing, class I alleles yielded a strong positive slope (+0.690, pooled *q* = 0.000065). This slope was anchored by protective *HLA-A*02:01* (lower viral DNA and lower MS risk) and risk-increasing *HLA-A*03:01* (higher viral DNA and higher MS risk). Across the six primary pairings between distinct exposure and outcome cohorts (excluding same-biobank UKB–UKB pairs), every class II-minus-class I interaction estimate was negative, although class II retained a positive overall slope (+0.512; Fig. 5, A and B; Supplementary Table 5). Full class I FinnGen slopes remained positive across all four pairings even without *HLA-A*02:01*, whereas *HLA-A*-only intervals widened across zero (Supplementary Fig. 3A). Inside class II, *HLA-DRB1*04:04* coupled high blood EBV DNA to only modest MS risk, whereas *HLA-DRB1*15:01* and *HLA-DQB1*06:02* conferred strong MS risk (OR *≈* 2.30 in FinnGen) with minimal change in blood EBV DNA (Fig. 5A).

To resolve this class II split, we examined UK Biobank serum IgG associations against four EBV proteins: latent EBNA1, lytic switch ZEBRA (BZLF1), early antigen EA-D, and lytic capsid VCA-p18^6^. This panel covered 40 alleles assayed in both viral DNA and serology (18 class I, 22 class II; Table 1; Fig. 5, C and D). Because *HLA-DRB1*15:01* was unassayed, its linked *HLA-DQB1*06:02* allele served as the primary proxy. Class I and class II diverged sharply on latent EBNA1. In class I, allelic blood EBV DNA associations correlated positively with IgG across every viral phase, including both latent EBNA1 (*ρ* = +0.581) and lytic VCA-p18 (*ρ* = +0.841). In class II, however, allelic blood EBV DNA associations correlated positively with lytic VCA-p18 IgG (*ρ* = +0.514) yet negatively with latent EBNA1 IgG (*ρ* = *−*0.481; Fig. 5C). Under allele-family jackknife resampling, this latent-minus-lytic correlation inversion (Δ*ρ* = *ρ*_EBNA1_ *− ρ*_VCA-p18_) was strongly negative in class II (Δ*ρ* = *−*0.995, *P* = 0.000458, pooled *q* = 0.00471), whereas in class I it was smaller and spanned zero (Δ*ρ* = *−*0.260; Fig. 5D; Table 2). As a negative control on these same alleles, UK Biobank blood HHV-7 DNA positivity showed no detectable correlation with EBV DNA effects in either class (Supplementary Fig. 3B; Supplementary Table 5).

Across the 39 serology-assayed alleles imputed in FinnGen R12, we tested whether latent-minus-lytic IgG skew (*EBNA1 −ZEBRA*, the sharpest class II contrast alongside VCA-p18) improved MS fit beyond blood EBV DNA alone. Adding this skew raised in-sample weighted variance explained by Δ*R*^2^ = +0.241 under a working independent-allele model (pooled *q* = 0.00454; Table 2), and the conditional slope remained positive under allele-family clustering (Supplementary Table 5). Omitting *HLA-DQB1*06:02* reduced Δ*R*^2^ to +0.013, whereas omitting *HLA-DRB1*04:04* preserved the gain (Fig. 5E; Supplementary Fig. 3, C and D). Class I alleles led by *HLA-A*02:01* therefore couple lower blood viral DNA to lower MS odds, whereas class II alleles separate high-DNAemia capsid-coupled alleles from EBNA1-skewed MS risk anchored on *HLA-DQB1*06:02*.

## Discussion

Integrating 10 human datasets across biobank genetics, longitudinal blood B cells, paired blood–CSF single-cell profiles, and TCR repertoires reveals where antiviral containment and MS-associated immunity diverge. Rather than tracking one systemic viral-load measure, EBV-linked immunity separates along three biological dimensions: genetic susceptibility (class I viral control versus class II serological skew), pre-relapse activation in blood, and intrathecal niche remodeling. Before relapse on a single sequencing platform, peripheral blood B cells upregulate costimulatory, survival, and classical *HLA-A/B/C* transcripts (*ICOSLG*, *CD83*, *BCL2A1*) without inducing MHC class I peptide-processing machinery (*TAP* /*ERAP* or immunoproteasome). Across the blood–CSF border, CSF T cells elevate *GZMK* /*CXCR6* surveillance scores across diagnoses, and within shared CD8^+^ *αβ* clonotypes in MS/CIS. What separates MS/CIS CSF from controls is an intrathecal B-cell-helping CD4^+^ signature (*ICOS*, *PDCD1*, *CXCL13*) paired with myeloid MHC class II elevation and lower border-macrophage proportions. In parallel, depth-matched CSF CD4^+^ clonality rises in MS/CIS, and expanded clones upregulate cytotoxic transcripts relative to unexpanded single-cell clones.

Together, the pre-relapse blood and established CSF profiles point to a testable receptor–ligand axis connecting peripheral flare risk to intrathecal inflammation. In blood, same-instrument pairing identifies *ICOSLG* and *CD83* among the strongest pre-relapse B-cell shifts in CLIMB. Adding the host *LMP1* signature did not improve nested held-out donor classification, consistent with host *LMP1*-linked transcripts tracking viral state only indirectly and *LMP1* occurring in latency II (a resting-to-germinal-center viral program) as well as reactivation. Single-cell B-cell profiling^9^ (Supplementary Table 2) further partitions costimulatory ligands (*CD80*, *CD70*, *EBI3*, *CD86*) to CD11c-high activated memory B cells and MS genetic enrichment (*TBX21*, *CXCR3*, scDRS) to atypical B cells. That *TBX21* /*CXCR3* profile mirrors EBV-expanded T-bet^+^ CXCR3^+^ CNS-homing B cells that recruit inflammatory T cells in humanized mice ^14^. In UCSF and Münster CSF^18;19^, MS/CIS CD4^+^ T cells upregulate the cognate *ICOSLG* receptor *ICOS* alongside *PDCD1*, *CXCL13*, *IL21*, and *CD40LG*—a peripheral helper T-cell program^55^. This helper shift accompanies elevated myeloid MHC class II expression and higher B-lineage representation, paralleling active MS perivascular cuffs where B cells, CD4^+^ T cells, antibody-secreting cells, and Bruton’s tyrosine kinase-positive macrophages appose closely with sparse local *LMP1* ^17^. These patterns integrate with established B-cell injury mechanisms: viral–self cross-recognition (EBNA1/GlialCAM ^10^; EBNA1/ANO2^11^), HLA-DR-dependent memory B-cell activation of autoreactive CD4^+^ T cells ^12^ alongside EBV-reprogrammed *HLA-DR15* self-peptide presentation^13^, *LMP1* -mediated rescue of myelin-reactive CNS B cells^15^, and late-lytic CD4^+^ responses^16^. They also illustrate why anti-CD20 B-cell depletion^3^ suppresses relapses while leaving open which B-cell function is primary.

Our methodological controls also reconcile conflicting reports on CSF T-cell phenotypes and EBV TCR enrichment. Although expanded *GZMK* ^+^/*GZMH* ^+^ CD8^+^ T cells recognizing EBV epitopes occur in MS CSF^22^, our three-cohort comparisons show that baseline *GZMK* /*CXCR6* border upregulation is shared with IIH and healthy CSF. By contrast, *ICOS* –*PDCD1* –*CXCL13* helper expression and myeloid MHC class II remodeling distinguish MS/CIS CSF from controls. Because EBV-trained cytotoxic T cells also perform normal antiviral policing of infected B cells, intrathecal frequency or cytotoxic transcription alone cannot separate protective surveillance from collateral CNS injury. In blood-referenced bulk TCR screens^20^, read splitting uncovers upward regression-to-the-mean bias when one blood library is reused across two pooled EBV arms. On held-out blood reads, MS CSF enrichment was highest when autologous LCLs were included—though not statistically separated from lysate alone—and overlapped OND controls. Because autologous LCLs present both viral antigens and upregulated host self-peptides, bulk proliferation cannot separate viral from autoimmune targeting. Together with our finding that public verified databases match *<* 0.2% of CSF CD8^+^ T cells, this aligns with multimer and single-cell studies localizing EBV reactivity to discrete HLA-restricted clones ^21;23;24^. It also motivates reconstructing paired *αβ* TCRs directly from CNS T cells to test viral and self ligands.

At population scale, separating quantitative viral containment from qualitative antigen skew across HLA classes ^6;7^ offers one plausible interpretation of why Mendelian randomization on blood EBV DNA yielded null MS estimates^6;8^. Blood EBV DNA measures peripheral viral containment rather than lymphoid or CNS-border latency. Consistent with Keystone Epitope Theory^26;27^, class I alleles led by *HLA-A*02:01* couple lower viral DNA and lower antibody titers across viral phases to lower MS risk. Tighter viral containment may limit the antigenic pool before cross-reactive targeting escalates. Across the 22 class II alleles assayed in both viral DNA and serology, however, the DNA-to-antibody correlation flips sign between lytic capsid and latent EBNA1 (Δ*ρ* = *−*0.995). This inversion separates high-DNAemia capsid-coupled alleles (*HLA-DRB1*04:04*) from EBNA1-skewed MS risk anchored on *HLA-DQB1*06:02*. In established disease, chronic inflammation, epitope spreading, therapy, and index-event selection (where enrolling only diagnosed patients can distort associations between susceptibility factors and post-onset traits) can further decouple cross-sectional profiles from pre-onset susceptibility.

This study has three main groups of limitations. First, platform and sample-size constraints limit longitudinal and between-group power. Illumina platform segregation restricted strict pre-relapse pairing to 18 NovaSeq X Plus donors with zero overlap against the NovaSeq 6000 acute-relapse arm, within-subset single-cell B-cell tests were underpowered across eight batches, and small control cohorts widen confidence intervals on between-group clonality and UTHealth MS-versus-OND repertoire contrasts. Second, single-cell and repertoire resolution impose measurement boundaries. Droplet sequencing captures relative cell proportions rather than absolute counts per microliter of CSF, and blood B-cell versus paired CSF cohorts come from separate donor groups. In addition, Münster batch labels coincide one-to-one with specimens, UCSF barcode linking relies on 16-nucleotide prefixes across data releases, and curated multimer- or clone-verified TCR databases remain sparse for class II EBV and CNS self-antigens. Third, in biobank regressions, the 39-allele serological fit depends heavily on *HLA-DQB1*06:02* (the main assayed proxy in European-ancestry linkage disequilibrium with unassayed *HLA-DRB1*15:01*, *r*^2^ = 0.481), four pairings share FinnGen MS, and UKB–UKB pairings can overlap participants. Prospective single-platform blood and CSF multi-omics anchored to serial MRI—paired with split-baseline, paired-chain CNS TCR ligand mapping—can now directly test these biomarkers. Specifically, such cohorts can evaluate peripheral B-cell costimulation (*ICOSLG*, *CD83*) for relapse tracking and intrathecal helper and myeloid MHC class II remodeling as therapeutic endpoints across MS progression.

## Data availability

All primary datasets analyzed in this work are publicly available: longitudinal CD19^+^ B-cell bulk RNA-seq and single-cell B-cell transcriptomes in NCBI GEO accessions GSE344578 and GSE347634 and Zenodo record 22806570^9^; UCSF paired blood–CSF scRNA-seq, sorted B-cell subsets, and single-cell *αβ* TCR-seq in GEO accessions GSE133028 and GSE291328^18;23^; Münster paired blood–CSF scRNA-seq in GEO accession GSE138266 and Figshare record 14356661^19^; Baier paired blood–CSF FLASH-seq in GEO accession GSE346009^41^; UTHealth ex vivo and antigen-stimulated TCR repertoires in GEO accession GSE250037^20^; curated TCR specificity records from VDJdb, McPAS-TCR, and IEDB^42–44^; and HLA summary statistics from Schmidt et al. ^6^, Nyeo et al.^7^, Butler-Laporte et al. ^47^, and the FinnGen Release 12 public results portal (endpoint G6_MS, https://www.finngen.fi/en/access_results; cohort design ^45^, HLA imputation pipeline ^46^). Reproducible analysis code, compact derived donor and allele tables, automated verification tests, and step-by-step R Markdown walkthrough reports are available at https://github.com/AsiaeeLab/keystone-ms-compartments.

## Acknowledgments

We thank the investigators and study participants of the CLIMB, UCSF, Münster, Munich, UTHealth, UK Biobank, All of Us, and FinnGen cohorts for making de-identified human single-cell, repertoire, and genetic datasets publicly available. During the preparation of this work, the authors used Gemini (Google) and Codex (OpenAI) in order to assist with code debugging, data visualization, and manuscript editing. After using these tools, the authors reviewed and edited the content as needed and take full responsibility for the content of the publication.

## Author contributions

A.A. conceived the cross-compartment analytical framework, designed and verified the statistical and bioinformatic models, generated the display items, and wrote the manuscript; S.A.M. and E.J.P. developed the immunogenetic and Keystone Epitope Theory biological framing and interpreted the compartmental and HLA findings; B.K. and A.G.K. provided clinical multiple sclerosis and neuroimmunology domain expertise and critically revised the manuscript; all authors approved the final manuscript.

## Supplementary material

Supplementary Fig. 1 presents CLIMB CD19^+^ bulk PCA, sequencing-instrument odds ratios, design overlap, normalization invariance, single-cell eligibility-floor sensitivity, and nested donor-held-out prediction. Supplementary Fig. 2 shows Münster donor-level replication, shared CD8^+^ clonotype depth controls, CD8^+^ equal-depth subsampling, UTHealth library/arm eligibility, and repertoire-wide false-discovery distributions. Supplementary Fig. 3 shows *HLA-A*02:01* omission sensitivity across eight pairings, multi-antigen EBV and blood HHV-7 DNA rank correlations, allele deletion influence on FinnGen Δ*R*^2^, and allele-family versus merged *DR/DQ* clustering intervals. Supplementary Notes 1 and 2 and Supplementary Tables 1–5 detail mathematical estimators, complete module gene lists, barcode/reference funnels, and extended contrast tables.

