## Supplementary Material for "Compartmentalization of Epstein–Barr virus-associated immunity in multiple sclerosis"

**2 Supplementary Note 2: Complete Gene Panels and Eligibility Funnels** **3**

**3 Supplementary Figures 1–3** **4**

**4 Supplementary Tables 1–5** **8**

#### 1 Supplementary Note 1: Mathematical Formulations and Statistical Estimators

##### 1.1 Same-instrument within-donor and covariate-adjusted peripheral B-cell models

Let $i \in \{1, \ldots, N_{\text{pair}}\}$ index independent relapsing–remitting multiple sclerosis (RRMS) donors contributing purified peripheral blood $\text{CD19}^+$ B-cell RNA-seq libraries in both clinical remission ($s = 0$) and strict pre-relapse ($s = 1$, $-90 \leq t < 0$ days prior to relapse onset) on Illumina NovaSeq X Plus ($N_{\text{pair}} = 18$ donors, 36 libraries). Excluding rearranged immunoglobulin and T-cell receptor segment genes ($\mathcal{G}_{\text{non-VDJ}}$), the library-level score of prespecified gene module $M \subset \mathcal{G}_{\text{non-VDJ}}$ is

$$Y_{i,s}^{(M)} = \frac{1}{|M|} \sum_{g \in M} \log_2(\text{TPM}_{i,s,g} + 1)\,, \tag{1}$$

triangulated against non-VDJ renormalized transcripts per million ($\text{TPM}_{i,s,g}^{\text{non-VDJ}}$, rescaled to $10^6$ across $h \in \mathcal{G}_{\text{non-VDJ}}$) and tximport length-scaled edgeR trimmed mean of M-values (TMM) $\log_2 \text{CPM}$. Exact two-sided $P$ values for the paired shift $\Delta_i^{(M)} = Y_{i,1}^{(M)} - Y_{i,0}^{(M)}$ are obtained by enumerating all $2^{18} = 262{,}144$ sign assignments $\boldsymbol{\varepsilon} \in \{-1, +1\}^{18}$ under $H_0 : \mathbb{E}[\Delta_i^{(M)}] = 0$. Across the full single-platform cohorts (Design B: $N = 29$ NovaSeq X Plus RRMS donors, 47 libraries; Design C: $N = 42$ NovaSeq 6000 RRMS donors, 77 libraries), donor $i$ with $m_i$ contributed visits receives per-visit weight $w_{i,v} = 1/m_i$ (so $\sum_v w_{i,v} = 1$ per donor) in weighted least squares adjusting for age, sex, and disease-modifying therapy class, with finite-sample donor-cluster sandwich variance.

#### 1.2 Donor-pseudobulk blood–CSF T-cell reprogramming, depth-equalized clonality, and dual-denominator myeloid niche

For donor $i$, anatomical compartment $c \in \{\mathrm{PB}, \mathrm{CSF}\}$, and leukocyte lineage $\ell$ (across B, ASC, myeloid, CD4, CD8, and NK lineages) containing $|\mathcal{C}_{i,c,\ell}| \geq 10$ quality-controlled cells ($\geq 3$ in plate FLASH-seq), UMI counts $U_{i,c,k,g}$ are summed to form the donor-compartment-lineage pseudobulk

$$Z_{i,c,\ell,g} = \ln\left(1 + 10^4 \cdot \frac{\sum_{k \in \mathcal{C}_{i,c,\ell}} U_{i,c,k,g}}{\sum_h \sum_{k \in \mathcal{C}_{i,c,\ell}} U_{i,c,k,h}}\right). \tag{2}$$

For $\ell \in \{\mathrm{CD4}, \mathrm{CD8}\}$, the anatomical reprogramming contrast between the 18-gene border-surveillance module $\mathcal{B}$ and 10-gene vascular cytolytic/egress module $\mathcal{V}$ is

$$\Delta S_{i,\ell} = \left(\bar{Z}_{i,\mathrm{CSF},\ell,\mathcal{B}} - \bar{Z}_{i,\mathrm{CSF},\ell,\mathcal{V}}\right) - \left(\bar{Z}_{i,\mathrm{PB},\ell,\mathcal{B}} - \bar{Z}_{i,\mathrm{PB},\ell,\mathcal{V}}\right). \tag{3}$$

For paired $\alpha\beta$ clonotypes $\kappa \in \mathcal{K}_{i,\ell}^{\mathrm{shared}}$ observed in both compartments of donor $i$, equal-clone-weighted intrathecal imprinting is

$$\Delta S_{i,\ell}^{\mathrm{shared}} = \frac{1}{|\mathcal{K}_{i,\ell}^{\mathrm{shared}}|} \sum_{\kappa \in \mathcal{K}_{i,\ell}^{\mathrm{shared}}} \left[\left(\bar{Z}_{i,\mathrm{CSF},\kappa,\mathcal{B}} - \bar{Z}_{i,\mathrm{CSF},\kappa,\mathcal{V}}\right) - \left(\bar{Z}_{i,\mathrm{PB},\kappa,\mathcal{B}} - \bar{Z}_{i,\mathrm{PB},\kappa,\mathcal{V}}\right)\right]. \tag{4}$$

To eliminate unequal capture depth ($n_{i,\mathrm{PB},\ell} > n_{i,\mathrm{CSF},\ell}$) when comparing TCR clonal architecture, $R = 256$ subsamples without replacement of common size $m_{i,\ell} = \min(n_{i,\mathrm{CSF},\ell}, n_{i,\mathrm{PB},\ell})$ are drawn in both compartments to compute rarefied Gini and $\geq 2$-cell clone shares. For CSF myeloid remodeling across cohorts $h \in \{\mathrm{UCSF}, \mathrm{Münster}\}$, both the conditional within-myeloid percentage $p_{i,c}^{\mathrm{cDC}|\mathrm{Mye}} = 100\, N_{i,c}^{\mathrm{cDC}} / N_{i,c}^{\mathrm{Mye}}$ and the pan-leukocyte percentage $p_{i,c}^{\mathrm{cDC}|\mathrm{All}} = 100\, N_{i,c}^{\mathrm{cDC}} / N_{i,c}^{\mathrm{QC}}$ (alongside border macrophages $N_{i,c}^{\mathrm{BAM}} / N_{i,c}^{\mathrm{QC}}$) are combined using stratified weights $w_h \propto n_{h,1} n_{h,0} / (n_{h,1} + n_{h,0})$ and exact stratified label-permutation nulls.

#### 1.3 Reciprocal binomial blood-read splitting for stimulated TCR repertoires

Given ex vivo peripheral blood TCR$\beta$ read counts $C_{i,\mathrm{PB},\tau}$ across clonotypes $\tau$, reusing $\hat{f}_{i,\mathrm{PB},\tau}$ both to select 6-day antigen-expanded clones ($\hat{f}_{i,A,\tau} \geq 5\hat{f}_{i,\mathrm{PB},\tau}$) and to evaluate $\hat{f}_{i,\mathrm{CSF},\tau} - \hat{f}_{i,\mathrm{PB},\tau}$ conditions on downward sampling noise in blood ($\mathbb{E}[\hat{f}_{i,\mathrm{PB},\tau} \mid \hat{f}_{i,A,\tau} \geq 5\hat{f}_{i,\mathrm{PB},\tau}] < f_{i,\mathrm{PB},\tau}$). Across $b = 1, \ldots, 64$ splits, we draw

$$C_{i,\mathrm{PB},\tau}^{(b,1)} \sim \mathrm{Binomial}\left(C_{i,\mathrm{PB},\tau},\, \tfrac{1}{2}\right), \qquad C_{i,\mathrm{PB},\tau}^{(b,2)} = C_{i,\mathrm{PB},\tau} - C_{i,\mathrm{PB},\tau}^{(b,1)}, \tag{5}$$

call responsive clones exclusively on one half ($\mathrm{PB}_{\mathrm{call}}$), and evaluate top-1% CSF enrichment exclusively against the independent complement ($\mathrm{PB}_{\mathrm{eval}}$), averaging symmetrically over $(1 \to 2)$ and $(2 \to 1)$ while tracking $\mathrm{PB}_{\mathrm{eval}} - \mathrm{PB}_{\mathrm{call}}$ as an exact pure-blood bias diagnostic.

#### 1.4 Two-class inverse-variance weighted HLA regressions and serological $\Delta\rho$

Across classical two-field alleles $a \in \mathcal{A}_{\mathrm{I}} \cup \mathcal{A}_{\mathrm{II}}$ with $\mathrm{SE}_{a,\mathrm{EBV}} \leq 1$ and $\mathrm{SE}_{a,\mathrm{MS}} \leq 1$, class-specific slopes $b_{\mathrm{I}}$, $b_{\mathrm{II}} = b_{\mathrm{I}} + \delta$ minimize

$$\sum_{a \in \mathcal{A}_{\mathrm{I}} \cup \mathcal{A}_{\mathrm{II}}} \frac{1}{s_{a,\mathrm{MS}}^2} \left(\hat{\beta}_{a,\mathrm{MS}} - \alpha_{c(a)} - \left[b_{\mathrm{I}} + \delta\, \mathbb{I}(a \in \mathcal{A}_{\mathrm{II}})\right] \hat{\beta}_{a,\mathrm{EBV}}\right)^2, \tag{6}$$

with locus-qualified one-field allele-family cluster-robust covariance. Within each HLA class on the 40-allele multiplex serology panel (18 class I, 22 class II), latent-versus-lytic humoral coupling is quantified by the difference of two Spearman rank correlations on the exact same alleles,

$$\Delta\rho_C = \rho_C\left(\hat{\beta}_{\text{EBV}}, \hat{\beta}_{\text{EBNA1}}\right) - \rho_C\left(\hat{\beta}_{\text{EBV}}, \hat{\beta}_{\text{VCA-p18}}\right) \in [-2, +2], \tag{7}$$

with delete-one-allele-family jackknife ($t_{17}$ reference across 18 class II families) 95% confidence intervals and two-sided $P$ values, alongside blood HHV-7 DNA-read positivity controls ($N = 361{,}266$) on the same selected alleles.

### 2 Supplementary Note 2: Complete Gene Panels and Eligibility Funnels

- **Peripheral B-cell modules (Axis 1):** *COSTIM* (22 genes): *CD40*, *CD80*, *CD86*, *CD70*, *TNFSF9*, *TNFSF4*, *ICOSLG*, *CD83*, *EBI3*, *IL15*, *IL27*, *LTA*, *LTB*, *TNF*, *FAS*, *CD274*, *PDCD1LG2*, *TRAF1*, *CFLAR*, *BCL2A1*, *BATF*, *IRF4*. Classical MHC-I triad (3 genes): *HLA-A*, *HLA-B*, *HLA-C*. Loading/trimming (5 genes): *TAP1*, *TAP2*, *TAPBP*, *ERAP1*, *ERAP2*. Immunoproteasome (3 genes): *PSMB8*, *PSMB9*, *PSMB10*. Extended MHC-I (15 genes): classical triad plus *NLRC5*, *HLA-E*, *HLA-F*, *B2M*, loading/trimming, and immunoproteasome. MHC-II (13 genes): *CIITA*, *HLA-DRA*, *HLA-DRB1*, *HLA-DRB5*, *HLA-DQA1*, *HLA-DQB1*, *HLA-DPA1*, *HLA-DPB1*, *CD74*, *HLA-DMA*, *HLA-DMB*, *HLA-DOA*, *HLA-DOB*. Atypical B-cell/homing (14 genes): *TBX21*, *ITGAX*, *FCRL5*, *FCRL3*, *ZEB2*, *SOX5*, *MPP6*, *CXCR3*, *ITGA4*, *ITGB1*, *CXCR4*, *CXCR5*, *CCR7*, *SELL*.

- **Blood–CSF T-cell and intrathecal niche modules (Axes 2–3):** Border surveillance $\mathcal{B}$ (18 genes): *GZMK*, *GZMH*, *GZMA*, *CXCR6*, *CXCR3*, *ITGA4*, *CD27*, *PDCD1*, *TIGIT*, *LAG3*, *TOX*, *EOMES*, *IFNG*, *CCL4*, *CCL5*, *HLA-DRA*, *CD74*, *NKG7*. Vascular cytolytic/egress $\mathcal{V}$ (10 genes): *GZMB*, *PRF1*, *GNLY*, *FGFBP2*, *CX3CR1*, *S1PR1*, *S1PR5*, *KLF2*, *SELL*, *CCR7*. $\text{CD4}^+$ B-helper (10 genes): *ICOS*, *PDCD1*, *CXCL13*, *TIGIT*, *MAF*, *SH2D1A*, *IL21*, *CD40LG*, *CTLA4*, *TOX*. Cytotoxic $\text{CD4}^+$ (11 genes): *GZMK*, *GZMA*, *GZMH*, *PRF1*, *GNLY*, *NKG7*, *EOMES*, *IFNG*, *CCL4*, *CCL5*, *SLAMF7*. Single-cell myeloid MHC-II (8 genes): *CIITA*, *HLA-DRA*, *HLA-DRB1*, *HLA-DQA1*, *HLA-DQB1*, *HLA-DPA1*, *HLA-DPB1*, *CD74*. Myeloid sublineages within the 12-marker myeloid gate (*LYZ*, *LST1*, *AIF1*, *TYROBP*, *FCN1*, *S100A8*, *S100A9*, *CD1C*, *CLEC10A*, *FCER1A*, *CLEC4C*, *IL3RA*): cDC (*CLEC9A*, *CD1C*), border macrophage (*TREM2*, *APOE*, *C1QA*), and monocyte (*FCN1*, *S100A8*).

- **UCSF single-cell TCR-to-GEX barcode funnel:** 55,772 library-qualified paired TRA/TRB cells across 36 libraries (18 donors) $\rightarrow$ 48,468 manually annotated $\text{CD4}^+/\text{CD8}^+$ T cells (15,119 $\text{CD8}^+$: 3,198 CSF and 11,921 blood) and 44,279 specimen-scoped 16-nucleotide prefix matches to $5'$ GEX $\rightarrow$ 42,176 unique-specimen matches (resolving duplicate CIS31 PBMC library GSM5264669) $\rightarrow$ 38,673 cells across 15 unique-specimen paired donors.

- **Tier-1 public TCR$\beta$ reference funnel:** 110,547 compiled human specificity records $\rightarrow$ 5,563 Tier-1 multimer/clone-verified records $\rightarrow$ 5,562 after excluding Hayashi et al. discovery records $\rightarrow$ 5,284 records carrying exact *TRBV* gene calls (5,271 viral including 1,348 EBV, plus 13 CNS autoantigen records).

### 3 Supplementary Figures 1–3

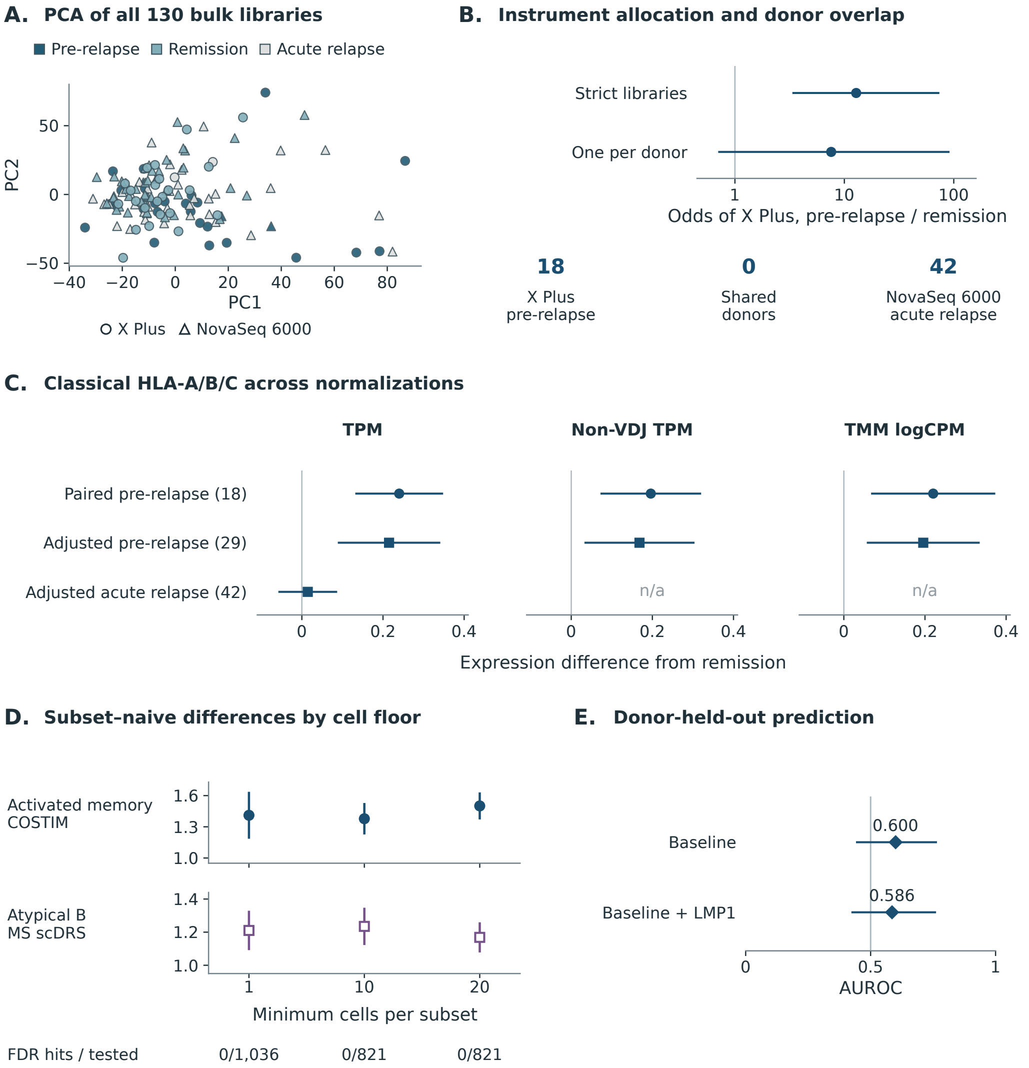

**Supplementary Fig. 1. Peripheral B-cell sequencing-instrument diagnostics, normalization invariance, single-cell eligibility floors, and donor-held-out prediction. A.** Principal component analysis (PC1 vs. PC2) of all 130 purified $CD19^+$ B-cell bulk RNA-seq libraries in GSE344578 colored by clinical state and shaped by Illumina instrument (circles, NovaSeq X Plus; triangles, NovaSeq 6000). **B.** Top: odds ratios (log scale) for NovaSeq X Plus versus NovaSeq 6000 allocation in strict pre-relapse versus remission libraries ($n = 88$ libraries, OR = 12.83, $P = 6.65 \times 10^{-6}$) and deterministic lowest-ID one-library-per-donor selection ($n = 34$ pre-relapse/remission donors within the 70-donor cohort, OR = 7.58, $P = 0.0531$). Bottom: donor counts demonstrating zero shared donors between the 18-pair NovaSeq X Plus pre-relapse design and the 42-donor NovaSeq 6000 acute-relapse design. **C.** Classical *HLA-A/B/C* triad estimates and 95% confidence intervals across sample-local $\log_2(\mathrm{TPM} + 1)$, non-VDJ renormalized TPM, and tximport length-scaled TMM $\log_2 \mathrm{CPM}$ in paired Design A ($n = 18$), adjusted Design B ($n = 29$), and acute-relapse Design C ($n = 42$). **D.** Stability of single-cell CD11c-high activated memory *COSTIM* and atypical B-cell MS scDRS contrasts relative to naive B cells across minimum subset cell floors of 1, 10, and 20 cells, with between-state false-discovery counts printed below (0 of 821 at $\geq 10$ cells). **E.** Nested five-fold donor-held-out AUROC in the 29-donor NovaSeq X Plus bulk cohort comparing baseline activation modules (0.600) against baseline plus the 500-gene host *LMP1* signature (0.586).

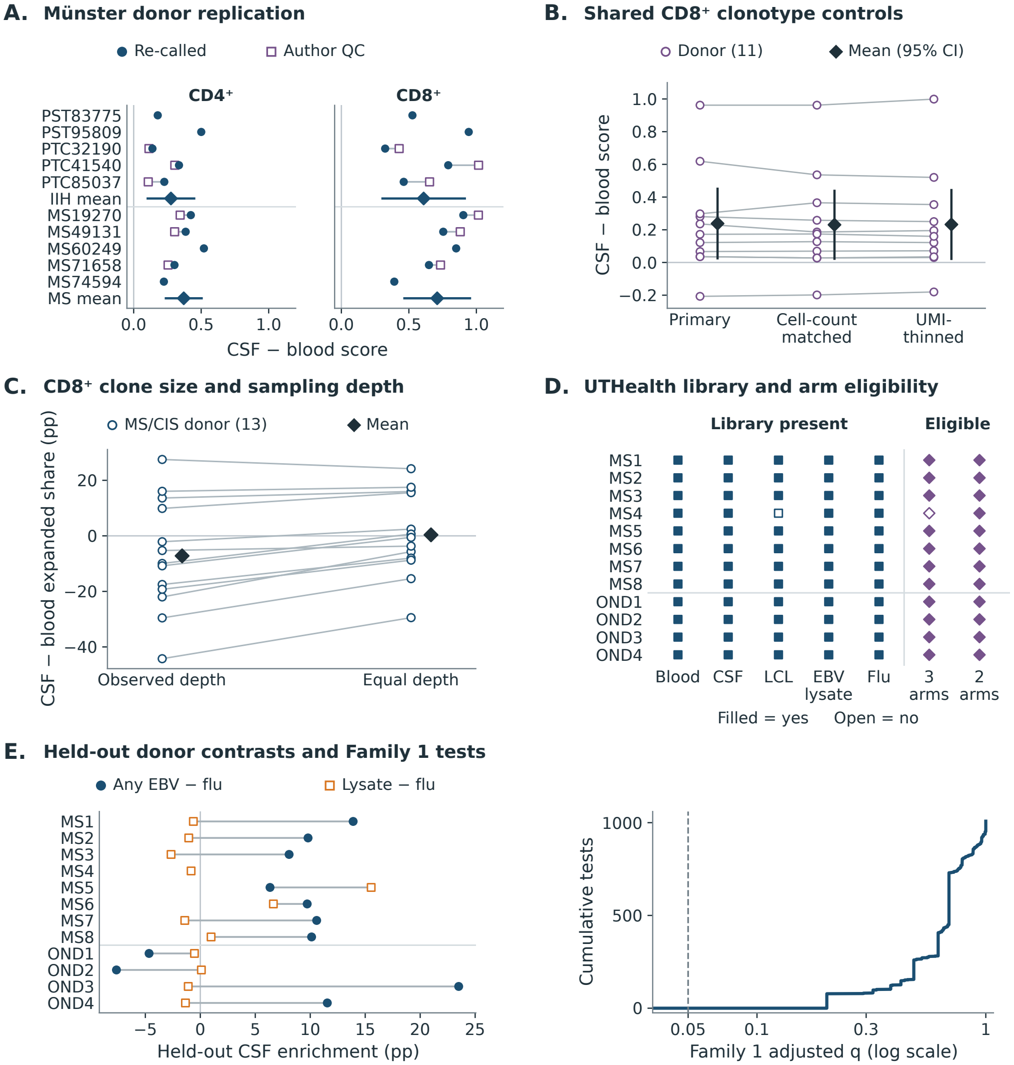

**Supplementary Fig. 2. Münster donor replication, shared-clonotype and sampling-depth controls, and UTHealth stimulated TCR repertoire diagnostics.** **A.** Donor-level CSF minus blood border-minus-vascular shifts across all 10 independently re-called Münster pairs (5 IIH controls, 5 MS; filled circles) overlaid with the 6 author-QC pairs (open squares) in $CD4^+$ and $CD8^+$ T cells. **B.** Stability of shared-clonotype $CD8^+$ CSF minus blood border-minus-vascular shifts across 11 UCSF MS/CIS donors under primary equal-clone weighting (+0.238), within-clone cell-count matching (+0.231), and binomial UMI thinning (+0.232). **C.** Resolution of naive $CD8^+$ expanded-clone ($\geq 2$ cells) depth bias across 13 UCSF MS/CIS scTCR donor pairs from observed library depth (mean $-7.20$ pp) to 256-draw equal-depth rarefaction (mean $+0.36$ pp). **D.** Specimen and 6-day antigen-culture availability matrix across the 8 paired MS and 4 paired OND donors in UTHealth GSE250037, illustrating why MS4 enters the two-arm lysate-minus-influenza contrast ($n = 8$) while lacking an LCL library for the three-arm contrast ($n = 7$). **E.** Left: donor-level held-out top-1% CSF enrichment comparing Any EBV minus influenza (filled circles) against EBV lysate minus influenza (open squares). Right: cumulative empirical distribution of Benjamini–Hochberg adjusted $q$ values across all 1,008 Family 1 repertoire contrasts (0 tests at $q \leq 0.05$).

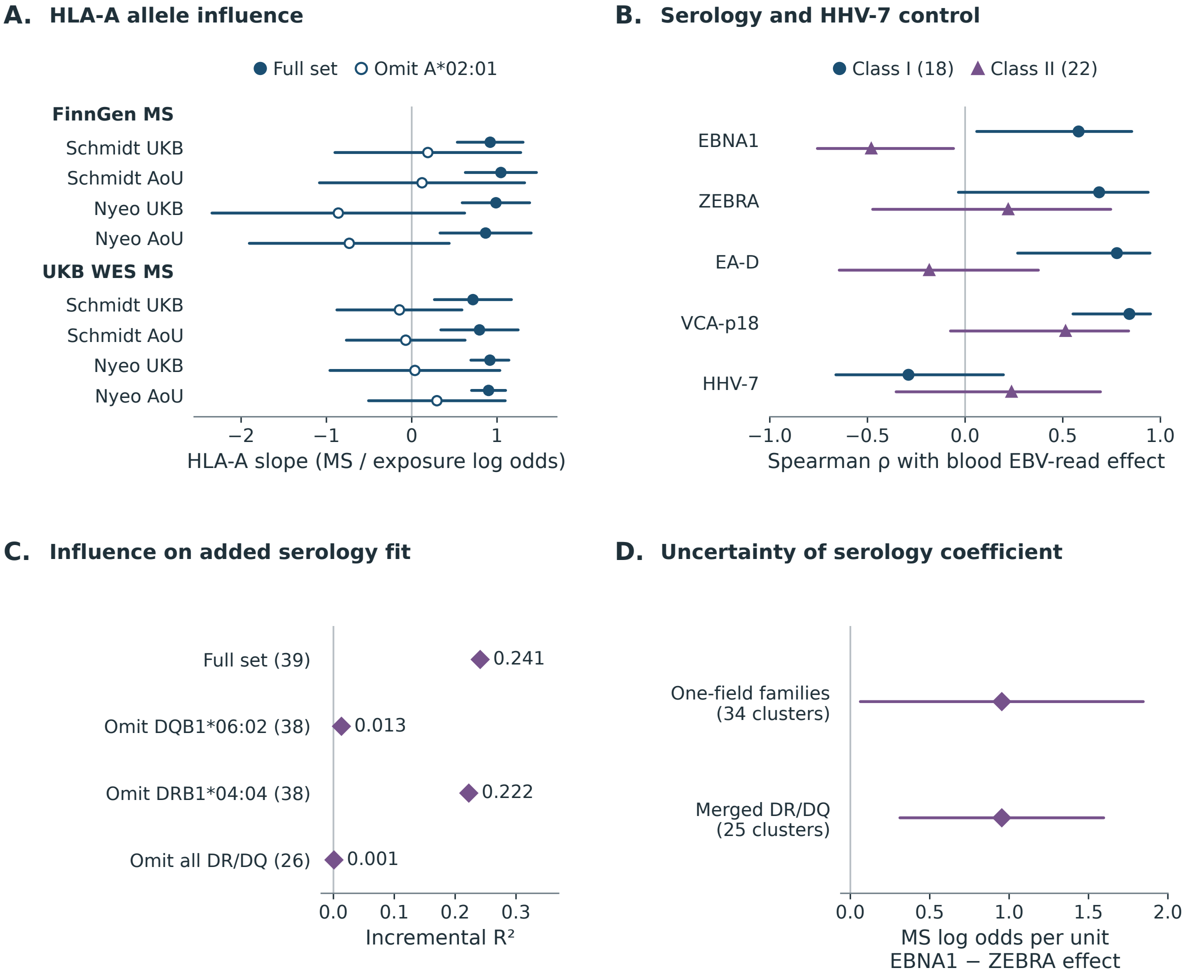

**Supplementary Fig. 3. HLA allele omission, multi-antigen EBV serological and blood HHV-7 DNA-read controls, and clustered covariance sensitivity.** **A.** Inverse-variance weighted *HLA-A* MS-on-EBV slopes across all eight exposure–outcome pairings for the complete allele set (filled circles; all 8 positive) versus omitting *HLA-A*02:01* (open circles; all 8 confidence intervals crossing zero). **B.** Spearman rank correlations ($\rho \in [-1, +1]$) between UK Biobank blood EBV-read allele effects and EBV IgG antibody associations (EBNA1, ZEBRA, EA-D, VCA-p18) plus UK Biobank blood HHV-7 DNA-read positivity ($N = 361{,}266$) on the same selected class I ($n = 18$ alleles; navy circles) and class II ($n = 22$ alleles; purple triangles) alleles. **C.** Incremental weighted variance explained ($\Delta R^2$) when adding *EBNA1−ZEBRA* serological skew to blood EBV-read positivity in FinnGen R12 MS across all 39 alleles (+0.241) versus omitting *HLA-DQB1*06:02* (+0.013), *HLA-DRB1*04:04* (+0.222), or all *HLA-DR/DQ* alleles (+0.001). **D.** Comparison of 95% confidence intervals for the FinnGen *EBNA1−ZEBRA* conditional regression slope (0.954) under primary one-field allele-family clustering (34 clusters; $P = 0.0367$, family $q = 0.167$) versus merged *DR/DQ* block clustering (25 clusters; variance sensitivity $P = 0.00528$).

### 4 Supplementary Tables 1–5

**Supplementary Table 1. Longitudinal peripheral CD19$^+$ B-cell contrasts and normalization sensitivity in GSE344578.** Primary estimates use sample-local $\log_2(\mathrm{TPM}+1)$ on non-VDJ transcripts; Design A uses exact $2^{18}$ donor sign-flip enumeration and Designs B/C use donor-weighted least squares.

| **Feature or diagnostic** | **Design and normalization** | **Estimate [95% CI]** | **Two-sided** $P$ | **Pooled** $q$ |
| --- | --- | ---: | ---: | ---: |
| X Plus vs. 6000 odds (pre vs. rem) | Strict libraries ($n = 88$ libs) | $12.83\ [3.35, 73.90]$ | $6.65 \times 10^{-6}$ | — |
| X Plus vs. 6000 odds (pre vs. rem) | Lowest ID, 1 lib/donor ($n = 34$) | $7.58\ [0.70, 91.46]$ | 0.0531 | 0.155 |
| *COSTIM* (22 genes) | Design A, primary TPM ($n = 18$) | $+0.236\ [+0.112, +0.360]$ | 0.000717 | 0.00695 |
| *COSTIM* (22 genes) | Design A, non-VDJ TPM ($n = 18$) | $+0.205\ [+0.075, +0.334]$ | 0.00372 | 0.0286 |
| *COSTIM* (22 genes) | Design A, TMM $\log_2$CPM ($n = 18$) | $+0.277\ [+0.128, +0.427]$ | 0.00111 | 0.0102 |
| Classical *HLA-A/B/C* triad | Design A, primary TPM ($n = 18$) | $+0.240\ [+0.132, +0.348]$ | 0.000160 | 0.00191 |
| Classical *HLA-A/B/C* triad | Design A, non-VDJ TPM ($n = 18$) | $+0.196\ [+0.074, +0.319]$ | 0.00447 | 0.0332 |
| Classical *HLA-A/B/C* triad | Design A, TMM $\log_2$CPM ($n = 18$) | $+0.220\ [+0.064, +0.377]$ | 0.00643 | 0.0450 |
| Classical *HLA-A/B/C* triad | Design B, primary TPM ($n = 29$) | $+0.215\ [+0.089, +0.341]$ | 0.00164 | 0.0147 |
| Classical *HLA-A/B/C* triad | Design C, NovaSeq 6000 ($n = 42$) | $+0.015\ [-0.058, +0.087]$ | 0.688 | 0.774 |
| *ICOSLG* | Design A, primary TPM ($n = 18$) | $+0.765\ [+0.430, +1.100]$ | 0.0000992 | 0.00129 |
| *HLA-B* | Design A, primary TPM ($n = 18$) | $+0.257\ [+0.129, +0.384]$ | 0.0000916 | 0.00123 |
| *HLA-C* | Design A, primary TPM ($n = 18$) | $+0.265\ [+0.142, +0.388]$ | 0.000191 | 0.00222 |
| *HLA-A* | Design A, primary TPM ($n = 18$) | $+0.198\ [+0.098, +0.298]$ | 0.000687 | 0.00675 |
| *CD83* | Design A, primary TPM ($n = 18$) | $+1.225\ [+0.502, +1.949]$ | 0.00221 | 0.0181 |
| *BCL2A1* | Design A, primary TPM ($n = 18$) | $+0.718\ [+0.286, +1.149]$ | 0.00310 | 0.0243 |
| Loading/trimming (*TAP/ERAP*) | Design A, primary TPM ($n = 18$) | $-0.020\ [-0.163, +0.124]$ | 0.770 | 0.835 |
| Immunoproteasome (*PSMB8–10*) | Design A, primary TPM ($n = 18$) | $-0.086\ [-0.289, +0.118]$ | 0.390 | 0.547 |
| MHC-II minus MHC-I balance | Design A, primary TPM ($n = 18$) | $+0.0044\ [-0.148, +0.157]$ | 0.958 | 0.971 |

**Supplementary Table 2. Single-cell peripheral B-cell subset localization in GSE347634 (29,595 B cells across 36 donors, $\geq 10$-cell floor).** Each contrast pairs a donor's subset pseudobulk against the same donor's naive B cells.

| Endpoint | Subset vs. naive ($n$ donors) | Estimate [95% CI] | Two-sided $P$ | Pooled $q$ |
|---|---|---|---|---|
| *COSTIM* module | CD11c-high memory ($n = 28$) | $+1.378$ $[+1.227, +1.529]$ | $5.51 \times 10^{-17}$ | $< 10^{-14}$ |
| *COSTIM* module | Atypical B cells ($n = 29$) | $+1.137$ $[+1.008, +1.266]$ | $5.60 \times 10^{-17}$ | $< 10^{-14}$ |
| *CD80* | CD11c-high memory ($n = 28$) | $+5.632$ $[+5.176, +6.088]$ | $2.15 \times 10^{-20}$ | $< 10^{-14}$ |
| *CD70* | CD11c-high memory ($n = 28$) | $+5.190$ $[+4.769, +5.611]$ | $1.68 \times 10^{-20}$ | $< 10^{-14}$ |
| *EBI3* | CD11c-high memory ($n = 28$) | $+4.940$ $[+4.462, +5.418]$ | $1.31 \times 10^{-18}$ | $< 10^{-14}$ |
| *CD86* | CD11c-high memory ($n = 28$) | $+2.818$ $[+2.228, +3.408]$ | $1.97 \times 10^{-10}$ | $6.01 \times 10^{-9}$ |
| *TBX21* | Atypical B cells ($n = 29$) | $+3.091$ $[+2.482, +3.700]$ | $1.41 \times 10^{-10}$ | $4.39 \times 10^{-9}$ |
| *CXCR3* | Atypical B cells ($n = 29$) | $+2.767$ $[+2.069, +3.465]$ | $8.37 \times 10^{-9}$ | $2.15 \times 10^{-7}$ |
| Normalized MS scDRS | Atypical B cells ($n = 29$) | $+1.235$ $[+1.122, +1.348]$ | $1.92 \times 10^{-19}$ | $< 10^{-14}$ |
| Normalized MS scDRS | CD11c-high memory ($n = 28$) | $+0.916$ $[+0.822, +1.010]$ | $2.19 \times 10^{-17}$ | $< 10^{-14}$ |

**Supplementary Table 3. Extended blood–CSF T-cell reprogramming, rarefied clonality, and dual-denominator intrathecal niche contrasts across UCSF, Münster, and Baier cohorts.**

| Compartment contrast | Cohort and unit ($n$) | Estimate [95% CI] | Two-sided $P$ | Pooled $q$ |
|---|---|---|---|---|
| $CD8^+$ border−vascular (CSF − PB) | UCSF all pairs ($n = 16$) | $+0.650$ $[+0.556, +0.744]$ | 0.0000305 | 0.000446 |
| $CD4^+$ border−vascular (CSF − PB) | UCSF all pairs ($n = 16$) | $+0.318$ $[+0.244, +0.393]$ | 0.0000305 | 0.000446 |
| $CD8^+$ border−vascular (CSF − PB) | Münster re-called ($n = 10$) | $+0.660$ $[+0.501, +0.818]$ | 0.00195 | 0.0163 |
| $CD4^+$ border−vascular (CSF − PB) | Münster re-called ($n = 10$) | $+0.324$ $[+0.228, +0.419]$ | 0.00195 | 0.0163 |
| $CD8^+$ diagnostic difference (MS − Ctrl) | UCSF paired (12 vs. 4) | $-0.029$ $[-0.516, +0.458]$ | 0.778 | 0.842 |
| Border macrophages / myeloid (pp) | Direct CSF (17 vs. 10) | $-23.72$ $[-42.70, -4.75]$ | 0.00101 | 0.00939 |
| Border macrophages / myeloid (pp) | Paired CSF − PB (16 vs. 9) | $-22.69$ $[-43.51, -1.87]$ | 0.00314 | 0.0245 |
| Border macrophages / all QC (pp) | Paired CSF − PB (16 vs. 9) | $-7.50$ $[-14.49, -0.50]$ | 0.0108 | 0.0584 |
| Myeloid MHC-II module | Paired CSF − PB (16 vs. 9) | $+0.346$ $[+0.054, +0.638]$ | 0.0229 | 0.0845 |
| Monocytes / myeloid (pp) | Direct CSF (17 vs. 10) | $-4.21$ $[-18.27, +9.85]$ | 0.216 | 0.400 |
| B + ASC / all QC leukocytes (pp) | Direct CSF (18 vs. 10) | $+1.78$ $[+0.18, +3.37]$ | 0.0146 | 0.0584 |

**Supplementary Table 4. Comparison of naive baseline-reuse versus 64-split cross-fitted TCR$\beta$ CSF enrichment in UTHealth GSE250037 and UCSF Tier-1 public screening.**

| Repertoire contrast (top-1% pp) | Evaluation baseline ($n$) | Estimate [95% CI] | Two-sided $P$ | Pooled $q$ |
|---|---|---:|---:|---:|
| Any EBV−Flu in MS | Naive PB reuse ($n = 7$) | $+10.98\ [+7.89, +14.08]$ | 0.0156 | 0.0584 |
| Any EBV−Flu pure-blood bias | $\text{PB}_{\text{eval}} - \text{PB}_{\text{call}}$ ($n = 7$) | $+0.72\ [+0.34, +1.10]$ | 0.0156 | 0.0584 |
| Any EBV−Flu in MS (threshold) | Held-out $\text{PB}_{\text{eval}}$ ($n = 7$) | $+9.53\ [+7.28, +11.79]$ | 0.0156 | 0.0584 |
| Any EBV−Flu in MS (competitive) | Held-out $\text{PB}_{\text{eval}}$ ($n = 7$) | $+9.79\ [+7.64, +11.94]$ | 0.0156 | 0.0584 |
| EBV lysate−Flu in MS (competitive) | Held-out $\text{PB}_{\text{eval}}$ ($n = 8$) | $+2.07\ [-3.06, +7.20]$ | 0.477 | 0.614 |
| Any EBV−Flu MS minus OND | Held-out $\text{PB}_{\text{eval}}$ (7 vs. 4) | $+4.10\ [-18.87, +27.07]$ | 0.439 | 0.596 |
| Tier-1 exact-*TRBV* latent EBV | UCSF $\text{CD8}^{+}$ MS−Ctrl ($n = 18$) | $-0.542\ [-2.909, +1.825]$ | 0.788 | 0.850 |

**Supplementary Table 5. Cross-biobank HLA class slopes, *HLA-A*02:01* deletion checks, and Schmidt S12 serological correlations.** Note that FinnGen pairings share one MS outcome cohort and UKB–UKB pairings share UK Biobank participants.

| Genetic or serological model | Allele set ($n$ alleles) | Estimate [95% CI] | Two-sided $P$ | Pooled $q$ |
|---|---|---:|---:|---:|
| Schmidt UKB → FinnGen *HLA-A* | Complete ($n = 18$) | $+0.920\ [+0.534, +1.305]$ | 0.000157 | 0.00189 |
| Schmidt UKB → FinnGen *HLA-A* | Omit *A*02:01* ($n = 17$) | $+0.189\ [-0.901, +1.278]$ | 0.716 | 0.796 |
| Schmidt AoU → FinnGen *HLA-A* | Complete ($n = 18$) | $+1.045\ [+0.628, +1.462]$ | 0.0000980 | 0.00129 |
| Schmidt AoU → FinnGen *HLA-A* | Omit *A*02:01* ($n = 17$) | $+0.121\ [-1.082, +1.323]$ | 0.832 | 0.882 |
| Schmidt UKB → FinnGen Class I | Complete ($n = 68$) | $+0.690\ [+0.423, +0.956]$ | 0.0000040 | 0.000065 |
| Schmidt UKB → FinnGen Class II | Complete ($n = 71$) | $+0.512\ [+0.244, +0.780]$ | 0.000407 | 0.00434 |
| Class I EBV vs. VCA-p18 ($\rho$) | Serology-matched ($n = 18$) | $+0.841\ [+0.552, +0.950]$ | 0.000545 | 0.00553 |
| Class I EBV vs. EBNA1 ($\rho$) | Serology-matched ($n = 18$) | $+0.581\ [+0.059, +0.853]$ | 0.0333 | 0.110 |
| Class I EBV vs. HHV-7 ($\rho$) | Serology-matched ($n = 18$) | $-0.290\ [-0.662, +0.196]$ | 0.221 | 0.400 |
| Class II EBV vs. VCA-p18 ($\rho$) | Serology-matched ($n = 22$) | $+0.514\ [-0.075, +0.837]$ | 0.0797 | 0.209 |
| Class II EBV vs. EBNA1 ($\rho$) | Serology-matched ($n = 22$) | $-0.481\ [-0.757, -0.059]$ | 0.0293 | 0.104 |
| Class II EBV vs. HHV-7 ($\rho$) | Serology-matched ($n = 22$) | $+0.238\ [-0.353, +0.693]$ | 0.415 | 0.573 |
| Class II $\Delta\rho$ (EBNA1 − VCA-p18) | Serology-matched ($n = 22$) | $-0.995\ [-1.480, -0.510]$ | 0.000458 | 0.00471 |
| FinnGen nested $\Delta R^2$ (*EBNA1−ZEBRA*) | Complete ($n = 39$) | $+0.241\ (F_{1,36} = 15.0)$ | 0.000436 | 0.00454 |
| FinnGen skew slope (1-field clusters) | 34 clusters ($n = 39$) | $+0.954\ [+0.063, +1.845]$ | 0.0367 | 0.119 |
